# Infection-activated hematopoietic stem cells harbor central trained immunity

**DOI:** 10.64898/2026.12.04.771175

**Authors:** Ruoqiong Cao, Brandon T. Tran, Zhijian Yu, Brinkley A. Morse, Haruhito Totani, Bailee N. Kain, Apoorva Thatavarty, Arushana A. Maknojia, Katie A. Matatall, Spencer Redding, Claudia Morganti, Stephanie Z. Xie, Keisuke Ito, Hu Chen, Katherine Y. King

## Abstract

Cellular mechanisms driving durable innate immune memory, or trained immunity, remain incompletely defined. We identify a previously unrecognized population of long-term hematopoietic stem cell–derived infection-activated HSCs (IA-HSCs) induced by diverse immunostimulatory agents, including *Mycobacterium avium*, Bacillus Calmette–Guérin (BCG), β-glucan, and lipopolysaccharide (LPS). IA-HSCs persist long-term, exhibit reduced mitochondrial activity, and retain stemness more effectively than conventional HSCs after infection. Transplantation of IA-HSCs alone provides naïve recipients with protection against secondary infection for at least four months. Macrophages derived from IA-HSCs display heightened metabolic activity and enhanced bacterial killing. Multi-omics profiling reveals IA-HSCs as transcriptionally and epigenetically distinct, aligning with myeloid-biased HSCs observed in humans following BCG vaccination or infection. These findings identify IA-HSCs as a central reservoir of trained immunity and reveal opportunities to enhance immunity against emerging pathogens and resistant infections.

## Introduction

Over the past decade, evidence from both human studies and animal models has steadily challenged the traditional view that immunologic memory is an exclusive property of the adaptive immune system. Trained immunity, also termed innate immune memory, refers to a phenomenon by which innate immune cells, such as macrophages, neutrophils, natural killer (NK) cells, or dendritic cells (DCs), exhibit enhanced responses to secondary challenge following primary stimulation(*1–3*). Trained immunity is characterized by heightened cytokine production, enhanced pathogen killing, and altered metabolic function, persisting for months after the initial immunologic challenge(*3–5*). These properties hold huge clinical potential as they could be useful to improve outcomes from emerging pathogens, hematopoietic stem cell transplant, and antibiotic-resistant infections.

Despite the clinical relevance of trained immunity, the mechanisms by which enhanced innate immune functions are encoded — including the specific cell populations and molecular hardware involved — remain poorly understood. Since terminally differentiated circulating innate immune cells are typically short-lived, investigators have proposed that long-term functional adaptations arise from long-lived progenitors in the bone marrow, a concept termed central trained immunity(*1*, *3*, *6–8*). Central trained immunity posits that hematopoietic stem and progenitor cells (HSPCs) undergo epigenetic and transcriptional reprogramming, enabling them to transmit memory-like properties to their progeny(*3*, *6–9*). Strikingly, transplantation studies have demonstrated that HSPCs from previously infected, or “trained” donors can confer protection to naive recipients upon transplantation and secondary challenge(*3*, *6*, *7*, *10*). These studies implicate HSPCs as reservoirs of trained immunity. While several reports suggested that long-term hematopoietic stem cells (LT-HSCs) may encode trained immunity(*6*, *11*), our recent work revealed that transplanting immunologically trained LT-HSCs alone failed to confer protection to recipient animals(*7*). Therefore, the precise cellular origin of central trained immunity, the cell dosage required, and the molecular underpinnings of this memory remain unknown.

We previously identified a stem cell-like population that emerges in the bone marrow of *Mycobacterium avium*-infected mice, termed infection-activated HSCs (IA-HSCs) (*7*). Here we show that transplantation of IA-HSCs alone is sufficient to confer durable, cross-protective trained immunity in an animal model. Moreover, we identify IA-HSC-like cell populations in bone marrow from vaccinated or infected humans. This work is a critical step toward defining the molecular underpinnings of central trained immunity to meet the long-term goal of developing this concept for future therapeutic benefit.

## Results

### BCG-induced central trained immunity is independent of adaptive immune memory

Previous work established that infection can durably reprogram hematopoietic stem and progenitor cells (HSPCs) to confer long-term innate immune protection. We showed that transplantation of *M. avium*-trained HSPCs reduced splenic bacterial burden following secondary challenge and generated macrophages with enhanced cytokine production, bacterial killing, and metabolic activity(*7*).

To further validate whether HSPCs encode sustained innate immune memory independently of adaptive immunity, we performed competitive transplantation using cKit-positive HSPCs trained with Bacillus Calmette-Guérin (BCG), the common tuberculosis vaccine strain, or untrained HSPCs into naive immunodeficient *Rag1^-/-^* mice. Use of *Rag1^-/-^* recipients excludes a potential effect of donor cells on recipient adaptive immune cells. Ten weeks later, mice were challenged with *M. avium* for four weeks (**Fig. 1A**). Both groups exhibited normal hematopoiesis following transplantation, indicating robust donor engraftment and no active ongoing infection in the transplant recipients (**Fig. S1A-B**). Mice that were transplanted with BCG-trained HSPCs demonstrated a lower splenic *M. avium* load compared with controls (**Fig. 1B, Fig. S1C**), demonstrating that BCG-trained HSPCs alone confer cross-protection against *M. avium* infection, even in mice lacking T and B cells.

**Figure 1.**
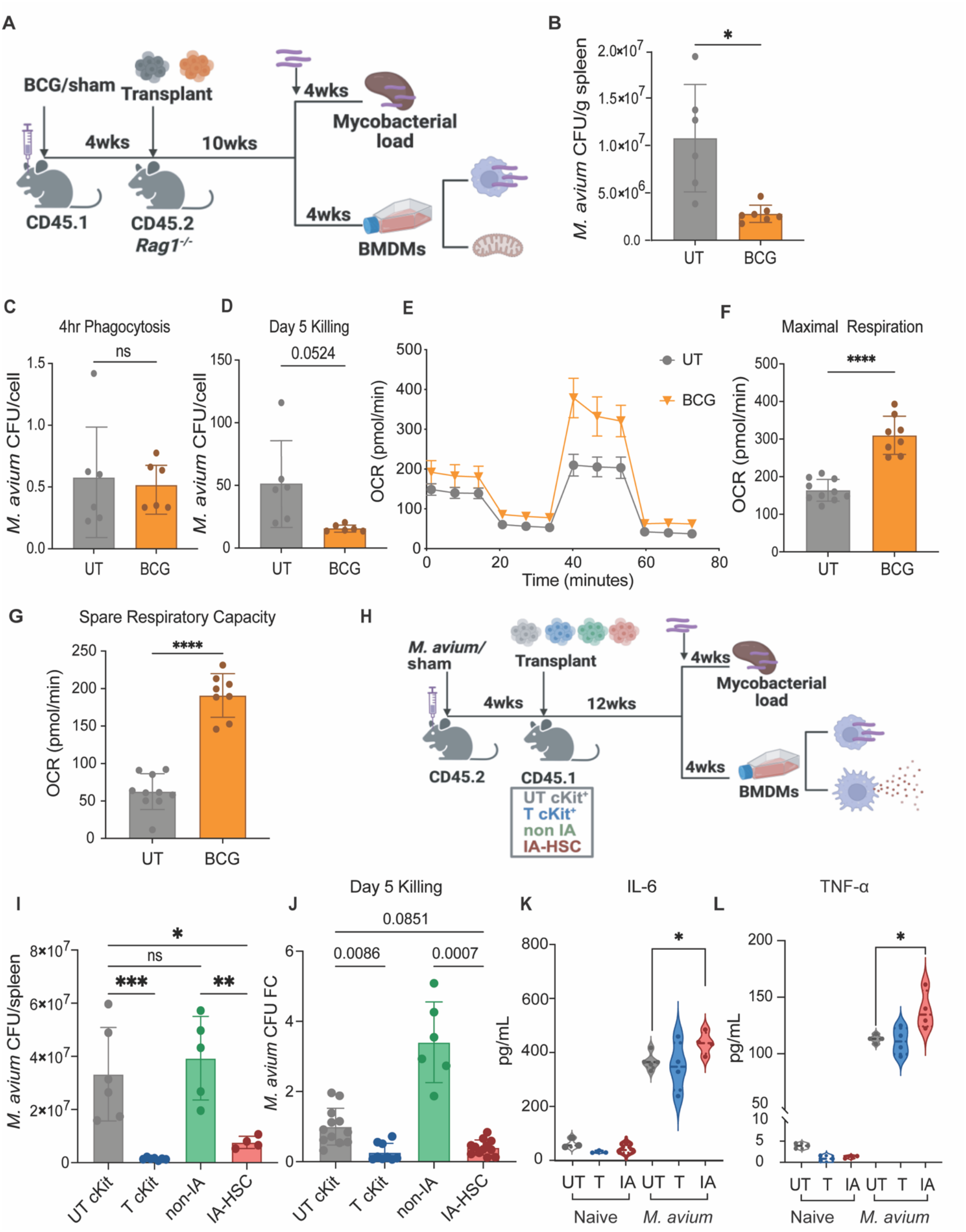
Central trained immunity is independent of adaptive immune memory and conferred by infection-activated HSCs (IA-HSCs) (A) Experimental design: Lin^-^cKit^+^ HSPCs (2×10^5^, CD45.1) from BCG-trained or control donors were transplanted with rescue bone marrow (2×10^5^, CD45.2) into *Rag1^-/-^* recipients (n=10-12). 10 weeks later, mice were challenged with *M. avium* (5×10^5^ CFU) (B). Unchallenged recipients were used to generate BMDMs for in vitro assay (C-G). (B) Splenic *M. avium* CFUs 4 weeks post-infection (n=4-5). (C, D) CFUs from donor-derived BMDMs, measured at 4 hours (phagocytosis) and day 5 (killing) (n = 6 technical replicates). (E) Seahorse Mito stress assays on naive vs BCG-trained donor-derived BMDMs (n=8-10 technical replicates from 4-5 donors). Oxygen consumption rate (OCR) following injection of oligomycin, FCCP, and antimycin A + rotenone. (F, G) Maximal respiration and Spare respiratory capacity of naive vs. BCG-trained BMDMs. (H) Transplant scheme using 2×10^5^ CD45.2 untrained cKit+ HSPCs, 2×10^5^ *M. avium*-trained cKit+ HSPCs, 3000 IA-HSCs, or 1×10^4^ trained cKit+ HSPCs excluding IA-HSCs (non-IA-HSCs) with 2×10^5^ CD45.1 rescue bone marrow transplanted into lethally irradiated CD45.1 recipients (n=12-14). After 12 weeks, transplanted mice were challenged with 2×10^6^ CFU *M. avium*, and spleen mycobacterial load was measured (I). Unchallenged mice were used to generate BMDMs for in vitro assay (J-L). (I) Splenic *M. avium* CFUs 4 weeks post-infection (n=4-5). (J) Fold change of M. avium CFUs from donor-derived BMDMs 5 days after challenge relative to 4 hours after exposure (n=4-6 technical replicates). (K, L) Interleukin-6 (IL-6) and tumor necrosis factor α (TNF-α) in BMDM supernatants 4 hours following *M. avium* infection (n=3-4). A-J data are representative of two independent experiments. Statistics: two-tailed unpaired t-test with Welch’s corrections (B-D, F-G, K-L) or ordinary one-way ANOVA (I, J). Mean ± SD are shown, *p < 0.05, **p < 0.01, ***p < 0.001, ****p < 0.0001. ns=nonsignificant.

We surmised that the protective effect of BCG-trained HSPCs was due to enhanced immune function of downstream macrophages. To test this, we generated bone marrow-derived macrophages (BMDMs) from donor-derived HSPCs recovered from recipient mice 14 weeks after transplant. We confirmed that no viable bacteria were detectable in the donor cells before transplant. Cultures yielded a uniform macrophage population (>95%) (**Fig. S1D**). Whereas initial bacterial uptake was equivalent between groups (**Fig. 1C**), BMDMs derived from BCG-trained HSPCs exhibited a reduction in bacterial load at 5 days post-infection compared to control BMDMs, indicative of enhanced bacterial killing (**Fig. 1D**).

Heightened oxidative phosphorylation has been reported as a central feature of trained immunity(*4*, *5*, *7*, *12*). We therefore performed the Seahorse Mito Stress Test on BMDMs derived from BCG-trained and untrained HSPCs. BCG-trained macrophages displayed increased oxygen consumption rate, basal respiration, and spare respiratory capacity compared to controls (**Fig. 1E-G**), suggesting enhanced oxidative phosphorylation and metabolic adaptability. Altogether, these data demonstrate robust central trained immunity encoded by HSPCs independent of the adaptive immune system, consistent with recent reports(*3*, *6–9*).

### Infection-activated hematopoietic stem cells (IA-HSCs) confer trained immunity

HSPCs are a heterogeneous group of cells consisting of long-term HSCs (LT-HSCs), short-term HSCs (ST-HSCs), and multipotent progenitors. The observation that transplant recipients are protected from secondary infection implies a role for LT-HSCs in supporting trained immunity, as they are the only cell type with bone marrow reconstitution capacity beyond a few weeks. However, we previously reported that transplantation of 250 trained LT-HSCs (defined as LK CD150^+^CD48^-^CD34^-^EPCR^+^) alone was not sufficient to confer immune protection to recipient mice(*7*). We therefore hypothesized that trained immunity may reside within a more specific subset of HSPCs. To investigate the cellular source of central trained immunity, we examined single-cell RNA sequencing (scRNA-seq) data of naive and *M. avium*-trained mice from our prior study(*7*). In trained mice, a unique population of cells emerged, expressing conventional HSC markers (Sca1, cKit, Slamf1/CD150) together with immune response genes associated with infection (CD81, CD9, Coro1a, CD93, Ptprc) and B cell markers (CD24a and CD72)(*13–17*). CD81 and CD9 have been implicated in HSC re-entry to quiescence following stress(*13*, *17*, *18*). In reference to their emergence upon infection, we named this subset “infection-activated HSCs (IA-HSCs)” and defined them as Lin^-^ cKit^+^ Sca1^+^ CD24a^+^ CD81^+^ CD9^+^ cells (**Fig. S1E**)(*7*).

To determine whether IA-HSCs serve as the cellular source of central trained immunity, we transplanted 3000 *M. avium*-trained IA-HSCs together with rescue bone marrow into lethally irradiated recipients (**Fig. 1H**). For comparison, we also transplanted mice with 2×10^5^ cKit^+^ HSPCs from naive mice (“untrained-cKit”), 2×10^5^ cKit^+^ HSPCs from *M. avium*-infected mice (“trained cKit”), or 1×10^4^ cKit^+^ cells excluding the IA-HSCs from *M. avium*-infected mice (“non-IA-HSCs”). The total number of transplanted cells was chosen based on the estimated frequency of LT-HSCs within each compartment to achieve uniform engraftment (**Fig. S1F-G**). Upon *M. avium* challenge at 12 weeks post-transplant, mice receiving trained cKit+ cells exhibited reduced splenic bacterial burden compared to those receiving untrained cells, affirming our prior observations. Strikingly, mice transplanted with 3000 IA-HSCs also exhibited reduced splenic mycobacterial burden compared with those receiving untrained ckit+ HSPCs. *In vivo* protection was conferred even though the number of cells transferred was two orders of magnitude less and engraftment in recipient mice was somewhat variable (**Fig. S1G**). Meanwhile, transplantation of trained HSPCs excluding IA-HSCs (non-IA-HSCs) conferred no protection (**Fig. 1I, Fig. S1H**).

Having established a functional role for IA-HSCs, we next sought to determine whether IA-HSCs generate downstream immune cells with altered functionality. We isolated donor-derived Lin^-^ cKit^+^ HSPCs from chimeric mice that had been transplanted sixteen weeks prior with untrained or trained cKit+ HSPCs, cKit+ HSPCs excluding IA-HSCs (non-IA-HSCs), or IA-HSCs, and differentiated them into BMDMs in vitro (**Fig. 1H**). All groups exhibited equivalent bacterial uptake at earlier time points (**Fig. S1I**); however, BMDMs derived from IA-HSCs displayed markedly enhanced bacterial clearance five days after infection compared with BMDMs derived from untrained HSPCs or trained non-IA-HSCs (**Fig. 1J**). Proinflammatory cytokines are commonly increased in the context of trained immunity(*7*, *12*, *19*). To assess the proinflammatory cytokine production of IA-HSC-derived BMDMs, we performed broad profiling of the supernatant of cultured BMDMs after *M. avium* challenge. BMDMs from IA-HSCs produced more interleukin-6 (IL-6) and tumor necrosis factor alpha (TNF-α) compared to BMDMs derived from untrained HSPCs (**Fig. 1K-L**). These findings identify IA-HSCs as the HSPC subset that durably encodes trained immunity and transmits enhanced antimicrobial and inflammatory capacity to downstream myeloid progeny.

### IA-HSCs are bona fide stem cells

Having established that IA-HSCs harbor functional central trained immunity, we sought to further characterize these cells in terms of their regenerative capacity and their origins. We transplanted 3000 phenotypically defined IA-HSCs (Lin^-^ cKit^+^Sca1^+^CD24a^+^CD81^+^CD9^+^) from *M. avium*-infected mice together with CD45.1 rescue whole bone marrow (WBM) into lethally irradiated recipient mice (**Fig. S2A**). Mice transplanted with 2×10^5^ cKit-enriched HSPCs from untrained or *M. avium*-trained mice were used as controls. IA-HSCs produced trilineage hematopoiesis as early as 4 weeks post-transplantation and achieved similar engraftment levels to controls at 12 weeks post-transplantation, indicating robust repopulation capacity (**Fig. 2B-C**). Further, we conducted secondary transplantation, a gold standard test for stem cell regeneration (**Fig. 2C**). Remarkably, an equal number of IA-HSCs achieved superior secondary engraftment compared to LT-HSCs (Lin^-^cKit^+^CD150^+^CD48^-^CD34^-^) from *M. avium*-infected mice (**Fig. 2C**), establishing IA-HSCs as bona fide HSCs with long-term self-renewal capacity.

**Figure 2.**
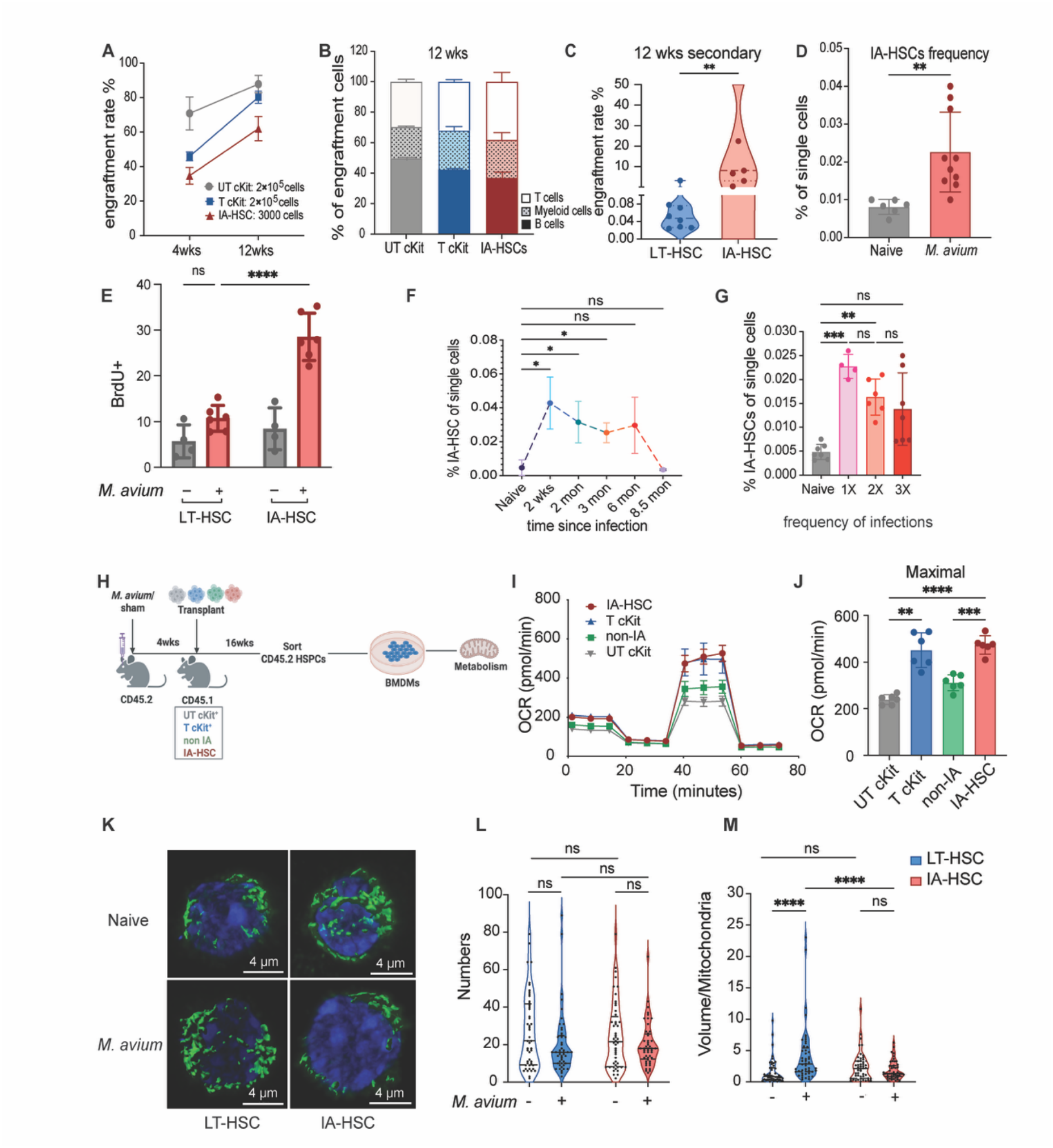
IA-HSCs display durable self-renewal and metabolic resilience. (A) Donor-derived CD45.2^+^ cells engraftment at 4- and 12-week post-transplant of untrained cKit^+^, *M. avium*-trained cKit^+^, or IA-HSCs (n=10-12). Mean ± SEM are shown. (B) Lineage output of donor-derived hematopoiesis. Mean + SEM are shown. (C) Secondary transplantation assay comparing the long-term repopulating capacity of IA-HSCs and LT-HSCs isolated from primary chimeras. Median and quartiles are shown. (D) Frequency of IA-HSCs 4 weeks post *M. avium* infection vs naive (n=6-10). (E) BrdU incorporation in IA-HSCs vs. LT-HSCs 2 weeks after *M. avium* infection (n=4-6). (F) Frequency of IA-HSCs at indicated time points following *M. avium* infection (n=4-8). (G) Frequency of IA-HSCs following 1, 2, or 3-month *M. avium* injections compared to naive controls (n=4-7). (H) Schematic for in vitro generation of donor-derived BMDMs from transplanted HSPCs. (I, J) Seahorse Mito Stress Test of BMDMs in (J) oxygen consumption rate and (K) maximal respiration. Mean ± SD are shown (n=6). (K) Representative confocal microscopy images of naive vs *M. avium*-infected IA-HSCs or LT-HSCs stained with DAPI (Blue) and Tomm20 (Green). (K, M) Quantification of mitochondrial number and volume in IA-HSCs vs LT-HSCs upon 4 weeks of *M. avium* infection vs naïve (n=48 cells per group). Median and quartiles are shown. A-C, G-J data are representative of two independent experiments. Statistics: One-way ANOVA (A-B, F-J), Mann-Whitney test (C), two-tailed unpaired t-test with Welch’s corrections (D), two-way ANOVA (E, L-M). ns=nonsignificant, *p<0.05, **p < 0.01, ***p < 0.001, ****p < 0.0001.

To determine whether IA-HSCs can give rise to LT-HSCs or vice versa, we transplanted either purified IA-HSCs or LT-HSCs (Lin^-^cKit^+^CD150^+^CD48^-^CD34^-^) into lethally irradiated recipients and quantified IA-HSC and LT-HSC frequency in reconstituted marrow. Both groups of recipients achieved robust multilineage engraftment. The frequency of LT and IA-HSC stabilized at a similar level in both groups, indicating that IA-HSCs can generate LT-HSCs and vice versa (**Fig. S2B-G**). Thus, bidirectional interconversion between these two stem cell states can occur under extreme conditions of lethal irradiation and transplantation.

Upon closer examination, we found that IA-HSCs and SLAM-HSCs are not mutually exclusive populations (**Fig. S2H**), approximately 18-50% of IA-HSCs express canonical SLAM HSC markers (CD150^+^CD48^-^) and 1-20% of LT-HSCs meet the phenotypic definition of IA-HSCs (**Fig. S2I-J**). To estimate the stem cell number contained within the IA-HSC population, we performed extreme limiting dilution analysis**(Fig. S2K**)(*20*).

We demonstrated that an estimated 1 in 138 IA-HSCs possesses long-term repopulating capacity, whereas that frequency is about 1 in 981 for Lin^-^cKit^+^ HSPCs (**Fig. S2K-L**). Thus, IA-HSCs exhibit self-renewal and repopulating potential.

### IA-HSCs persist for six months after infection

We found that the frequency of IA-HSCs increased upon *M. avium* infection (**Fig. 2D**). We hypothesized that newly emerging IA-HSCs preferentially arise through proliferation of preexisting IA-HSCs during infection. To test this, we performed a BrdU incorporation assay to compare cell division in IA-HSCs and LT-HSCs in naive and *M. avium*-infected mice. At baseline, both populations exhibited low BrdU incorporation, consistent with a quiescent state. Two weeks after infection, IA-HSCs exhibited a marked increase in BrdU incorporation, whereas LT-HSCs showed only minimal changes (**Fig. 2E**). These findings indicate that IA-HSCs are more proliferative than LT-HSCs during *M. avium* infection and suggest that preferential expansion of IA-HSCs may contribute to their accumulation during infection.

Next, we investigated the persistence of IA-HSCs after *M. avium* infection. We found that IA-HSC frequency remained elevated up to 6 months post-infection but declined by 8-9 months along with the overall health of the infected mice (**Fig. 2F**). We observed enlarged spleens in *M. avium*-infected mice at 6 months post-infection, consistent with an ongoing inflammatory state. Furthermore, we tested whether IA-HSC frequency would be boosted by increased infection frequency. After one, two, or three administrations of *M. avium*, IA-HSC frequency was similar, indicating that IA-HSC frequency is *M. avium* dosage independent (**Fig. 2G**).

### Macrophages derived from IA-HSCs exhibit enhanced metabolism

Given that immunologic exposure has been reported to cause metabolic rewiring in innate immune cells(*4*, *5*, *7*, *12*, *21*), we investigated whether BMDMs derived from IA-HSCs exhibit altered metabolism (**Fig. 2H**). Seahorse Mito Stress tests showed that BMDMs derived from IA-HSCs had increased oxygen consumption rate, including higher basal and maximal respiration, indicating a higher utilization of oxidative phosphorylation (**Fig. 2I-J, Fig. S2M**). Metabolic reprogramming of BMDMs from IA-HSCs to support enhanced mitochondrial function and metabolism could support the increased energetic demands of an augmented immune response.

We further investigated whether the metabolic alterations observed in macrophages are retained at the hematopoietic stem cell (HSC) level. Mitochondria, the centers of cellular metabolism(*22*), are known to exhibit dynamic morphological changes during stress(*23*). Typically, quiescent HSCs have been characterized by low mitochondrial mass(*23*), whereas mitochondrial mass increases in HSCs in multiple infection models, including *Salmonella typhimurium* and LPS stimulation(*24*). We compared the mitochondrial morphology of LT-HSCs and IA-HSCs under both naive and *M. avium*-infected conditions (**Fig. 2K**). We did not observe any differences in mitochondrial numbers between IA-HSCs and LT-HSCs, nor did *M. avium* infection alter mitochondrial numbers in either population (**Fig. 2L**). Consistent with expectations, we observed a significant increase in mitochondrial volume in LT-HSCs upon *M. avium* infection (**Fig. 2M**). In contrast, the mitochondrial volume of IA-HSCs remained unchanged under the same conditions, and mitochondrial volume was markedly lower in IA-HSCs compared to LT-HSCs in the *M. avium*-infected state (**Fig. 2M**). In summary, macrophages from IA-HSCs exhibit enhanced metabolism, and IA-HSCs maintain lower mitochondrial volume even in the setting of infectious stress.

### IA-HSCs confer cross-protection against mycobacterial infection

To determine whether IA-HSCs are specific to *M. avium* infection, we exposed mice to diverse infectious and inflammatory stimuli, including both chronic challenges, such as BCG or the fungal cell wall component β-glucan, and acute challenges like the gram-negative bacterial cell wall Toll-like receptor ligand LPS or influenza A virus (H1N1 PR8) (**Fig. 3A-B**). Consistent with our previous findings, IA-HSCs comprised less than 0.01% of nucleated WBM cells at steady state, but increased 2-3-fold following *M. avium* infection (**Fig. 3C**)(*7*). We found that BCG, β-glucan, and LPS also induced IA-HSC expansion, with more than 10-fold expansion noted after LPS stimulation (**Fig. 3C**). To gain mechanistic insight into factors driving IA-HSC formation, we tested whether IFN-γ alone is sufficient to induce IA-HSCs. IFN-γ exposure for seven days elicited robust IA-HSC emergence whereas exposure for one day was insufficient, identifying IFN-γ as a sufficient but dose-dependent upstream signal for IA-HSC induction (**Fig. S3A**). To determine whether IA-HSC induction depends on ongoing inflammation, we examined serum cytokine levels, including IFN-γ, IL-6, and TNF-α in β-glucan-treated mice one month after exposure. Cytokine levels were normal in these mice at the same time point that we detected elevated IA-HSC numbers (**Fig. 3C, Fig. S3B-D**), suggesting that IA-HSC persistence does not require continuous inflammatory stimulation.

**Figure 3.**
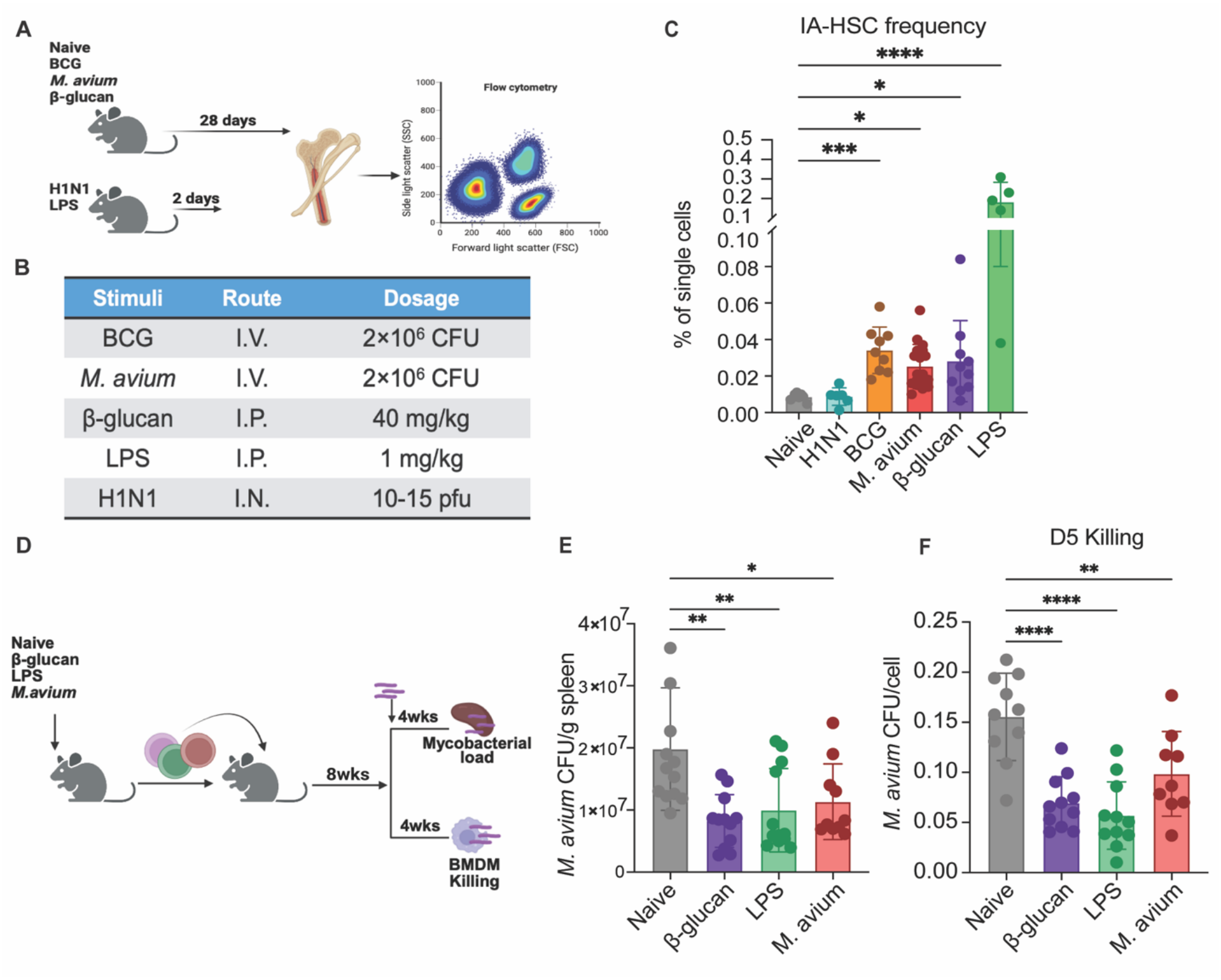
IA-HSCs are induced by multiple stimuli and confer cross-protection against secondary *M. avium* infection. (A) Experimental design to assess IA-HSCs induction after different inflammatory interventions. (B) Summary of stimulation route and dosage used. (C) Frequency of IA-HSC after challenge with different inflammatory training agents (n=6-10). (D) Transplant scheme: 2×10^5^ donor-derived CD45.2 untrained cKit^+^ or IA-HSCs trained with diverse inflammatory agents, together with 2×10^5^ CD45.1 rescue bone marrow. After 8 weeks, half of the transplanted mice were challenged with 2×10^6^ CFU *M. avium*, and spleen mycobacterial load was measured at 4 weeks post *M. avium* infection. The other half were not challenged but used to generate BMDMs for *in vitro* assays. (E) Spleen mycobacterial load 4 weeks after infection of transplant recipients (n=9-12). (F) CFUs from donor-derived BMDMs at the day 5 (killing, n=9-11). (A-D) Data are representative of two independent experiments; E and F are combined from two independent experiments. Statistics: C, E, and F, One-way ANOVA with Tukey’s multiple comparisons. Mean ± SD are shown. *p < 0.05, **p < 0.01, ***p < 0.001, ****p < 0.0001.

Prior studies have demonstrated that β-glucan can induce cross-protective trained immunity against tuberculosis, while LPS-induced trained immunity can provide protection against *S. pneumoniae* and SARS-CoV-2(*25–27*). To test whether IA-HSCs confer cross-protective trained immunity, we transferred IA-HSCs from β-glucan or LPS-trained mice together with rescue bone marrow into naive recipients and subsequently challenged them with *M. avium* (**Fig. 3D**). Mice that received IA-HSCs trained with either β-glucan or LPS displayed reduced splenic *M. avium* loads compared to mice receiving IA-HSCs from untrained mice, similar to the protection by IA-HSCs from *M. avium*-trained donors (**Fig. 3E, Fig. S3E**). Altogether, these data show that IA-HSCs alone confer broad, nonspecific *in vivo* host protection against mycobacterial infection.

Furthermore, we tested the bacterial killing capacity of BMDMs derived from IA-HSCs induced by β-glucan or LPS. Similar to BMDMs derived from IA-HSCs induced upon *M. avium* infection, BMDMs derived from alternately induced IA-HSCs displayed equivalent early bacterial uptake at the early time point (**Fig. S3F**) but greater bacterial clearance at 5 days post-infection (**Fig. 3F**), indicating equivalent phagocytosis but increased bacterial killing capacity. These results demonstrate that an array of training agents elicits IA-HSCs with durable capacity to transmit a trained phenotype to downstream innate immune cells and confer cross-protection to *M. avium* infection.

### IA-HSCs undergo transcriptional reprogramming characterized by interferon signaling, chemotaxis, and myeloid activation programs

Given the specific functionality of IA-HSCs, we hypothesized that they express distinct transcriptional programs compared to canonical LT-HSCs. To identify transcriptional differences, we conducted bulk RNA sequencing of IA-HSCs and LT-HSCs from mice that had been infected with *M. avium* one month prior. Differentially expressed gene (DEG) analysis identified 2495 DEGs that were altered in IA-HSCs compared to LT-HSCs (**Fig. 4A, S4A**). Upregulated genes included components of the type II interferon signaling (e.g., *Ifngr1*), chemotaxis-related genes (*Cx3cr1*, *Ccr1*, *Ccr2*, *Ccr5*, *Ccl9*), granulocyte/monocyte priming genes (*Mpo*), as well as transcription factor *Cebpα*. Prior studies have implicated C/EBPβ in LPS-trained immunity in HSCs, suggesting convergent myeloid-priming circuitry across inflammatory contexts(*6*, *28*). Gene set enrichment analysis (GSEA) using Gene Ontology (GO) gene sets corroborated enrichment of type II interferon signaling, leukocyte chemotaxis, and myeloid activation pathways in IA-HSCs compared to LT-HSCs (**Fig. S4A**).

**Figure 4.**
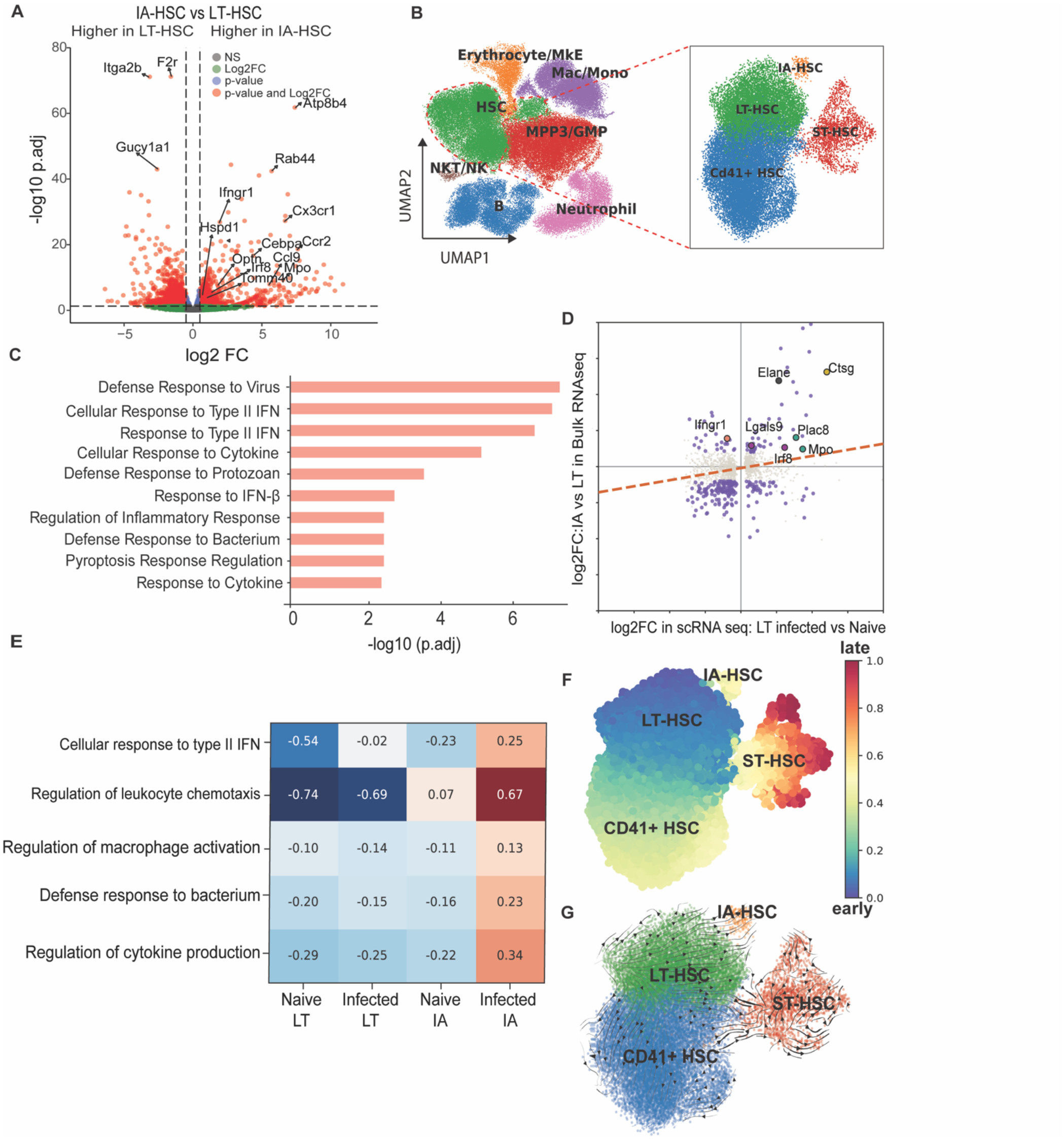
IA-HSCs exhibit a distinct inflammatory transcriptional program and arise from LT-HSCs. (A) Volcano plot of differentially expressed genes revealed by bulk RNA-seq of sorted IA-HSCs versus LT-HSCs from *M. avium*-infected mice (n=6). FDR<0.05; |log2FC|>0.5 by Benjamini–Hochberg. (B) Uniform manifold approximation and projection (**UMAP**) plotting of single-cell RNA sequencing (scRNA-seq) profiles of bone marrow populations from naive and *M. avium*-infected mice, after QC and Leiden clustering. The inset shows further subclustering of the HSC population. (C) scRNA-seq-based differential pathway analysis of IA-HSCs from *M. avium-*infected versus naive mice. (D) Correlation analysis showing genes amplified in IA-HSCs relative to LT-HSCs during infection. Log2FC for LT-HSC from *M. avium* infected versus naïve mice plotted against bulk RNAseq log2FC for IA-HSC versus LT-HSC from *M. avium* infected mice(*58*). (E) Heatmap of inflammatory and immune response pathways across LT-HSCs from naive and *M. avium*-infected animals, and IA-HSCs from naive and *M. avium*-infected animals. The values are pathway scores calculated using GSVA for each corresponding GO term. (F) Pseudotime relationships inferred using Palantir for HSC subpopulations. Cells are colored by Palantir-derived pseudotime values (0–1) representing relative progression along the inferred trajectory, from early (blue) to late (yellow/red) transcriptional states. (G) Transition matrix-based trajectory analysis reveals the differentiation path by which IA-HSCs emerge from LT-HSCs.

These findings were validated by independent reanalysis of a prior scRNA-seq dataset from *M. avium*-infected and naive mice bone marrow(*7*, *10*). We identified seven distinct cell populations based on established marker genes (**Fig. 4B**). IA-HSCs formed a discrete transcriptional cluster distinct from LT-HSCs, ST-HSCs, and CD41⁺ HSCs, which showed distinct upregulation of genes related to type II interferon signaling (e.g. *H2-Eb1*, *Gbp6*, *Gbp7*), affirming prior findings (**Fig. 4B, Fig. S4B-D**). GSEA hallmark pathways in biological process analysis further reinforced that IA-HSCs from infected mice are enriched in type I and type II interferon, response to pathogen, and cytokine response pathways (**Fig. 4C**), concordant with bulk RNA-seq results.

To determine whether the immune-associated transcriptional programs observed in IA-HSCs were induced by infection or reflected intrinsic properties of the cell state, we performed a four-condition comparison of LT-HSCs and IA-HSCs from naive and infected mice. We plotted the relative expression of genes when comparing IA-HSCs to LT-HSCs from infected mice versus the relative expression of genes when comparing LT-HSCs from infected and uninfected mice. This correlation plot highlights genes whose transcriptional response was amplified among IA-HSCs compared to LT-HSCs. (**Fig. 4D**). Indeed, while Type II interferon, chemotaxis, and myeloid-activation signatures were somewhat induced in LT-HSCs upon infection, they were already elevated in IA-HSCs under steady-state conditions and exhibited markedly enhanced activation after infection compared to LT-HSCs (**Fig. 4E**). These findings suggest that enhanced immune-response and myeloid-activation programs are defining features of the IA-HSC state, and IA-HSCs represent an immune-primed subset poised for rapid innate immune gene activation.

Within these data, we identified a small subset of interferon-stimulated genes, including *Irf1*, *Irf7*, *Stat1*, *Gbp6*, and *Gbp7*, that are strongly induced in IA-HSCs upon infection, consistent with enhanced responsiveness to intracellular pathogens (**Fig. S4D**). In line with our prior work showing durably enhanced chromatin accessibility at Gbp loci (e.g., *Gbp6*) across hematopoietic differentiation after *M. avium* infection, these data support interferon-responsive remodeling in IA-HSCs(*10*). We also observed a strong induction of *Plac8* (**Fig. S4B-D**), reported to activate ERK signaling and promote monocyte proliferation/activation, aligning with myeloid poising in IA-HSCs(*29*).

Unexpectedly, several adaptive-immunity-related genes were induced in IA-HSCs, including *Serpina3g* (for cytotoxic T-cell-associated), *Vpreb1*(B-cell percussor component), and multiple antigen processing and presentation genes (*H2-Eb1*, *H2-Q7*, *H2-Q6*, *H2-Ab1*) (**Fig. S4B-D**). We also found elevated expression of *Psmb8* (immunoproteasome 20S subunit beta 8), a regulator of protein homeostasis and inflammation that has been reported to increase in response to IFN-γ and to limit mitochondrial fission by targeting *Drp1* for degradation(*30*, *31*) (**Fig. S4B-D**). This observation is mechanistically consistent with our findings that IA-HSCs are more resistant than LT-HSCs to *M. avium*-induced mitochondrial fission (**Fig. 2L-N**). Collectively, these data suggest that IA-HSCs are a transcriptionally distinct population poised for enhanced immune-associated gene activation upon infectious challenge.

### Regulon and trajectory analyses indicate IA-HSCs are closely related to LT-HSCs and adopt stable immune-primed circuitry

To infer upstream regulators, we used the scRNA-seq data to quantify regulon activity and rank TFs by specificity for IA-HSCs (**Fig. S4E)**. *Ebf1* displayed the highest IA-HSCs specificity, indicating B-lineage poising (*Ebf1*, *Spib*, and *Pou2af1*). *Irf8*, a key interferon-responsive TF, was also enriched. *Irf8* supports sustained accessibility of immune-response loci, promoting myeloid lineage differentiation and maturation(*32*). In addition, *Irf8* has also been implicated in HSC self-renewal(*33*).

To define developmental relationships, we performed pseudo-time analysis, which revealed that IA-HSCs and ST-HSCs represent two distinct terminal-like states (**Fig. 4F**). This analysis indicates that IA-HSCs typically arise from LT-HSCs and are unlikely to revert to LT-HSC or ST-HSC in endogenous conditions. We further examined fate dynamics using CellRank2’s fate-mapping framework, which integrates RNA velocity with gene expression similarity to infer probabilistic cell state transitions, revealing a consistent directional flow from LT-HSCs toward IA-HSCs (**Fig. 4G**). Altogether, these analyses indicate that IA-HSCs likely originate from LT-HSCs.

### IA-HSCs exhibit a distinct chromatin accessibility landscape and undergo infection-induced epigenetic reprogramming

To begin to assess whether IA-HSCs are epigenetically distinct from other HSCs and to define how infection reshapes their chromatin landscape, we reevaluated our prior single-cell ATAC sequencing (scATAC-seq) dataset (*10*). Remarkably, scATAC-seq identified a discrete cluster of cells positioned adjacent to LT-HSCs that appeared at a frequency comparable to the transcriptionally defined IA-HSC population **(Fig. 5A)**, indicating a clear epigenomic correlate of the IA-HSC state. These data suggest that IA-HSCs are epigenetically distinct from LT-HSCs.

**Figure 5.**
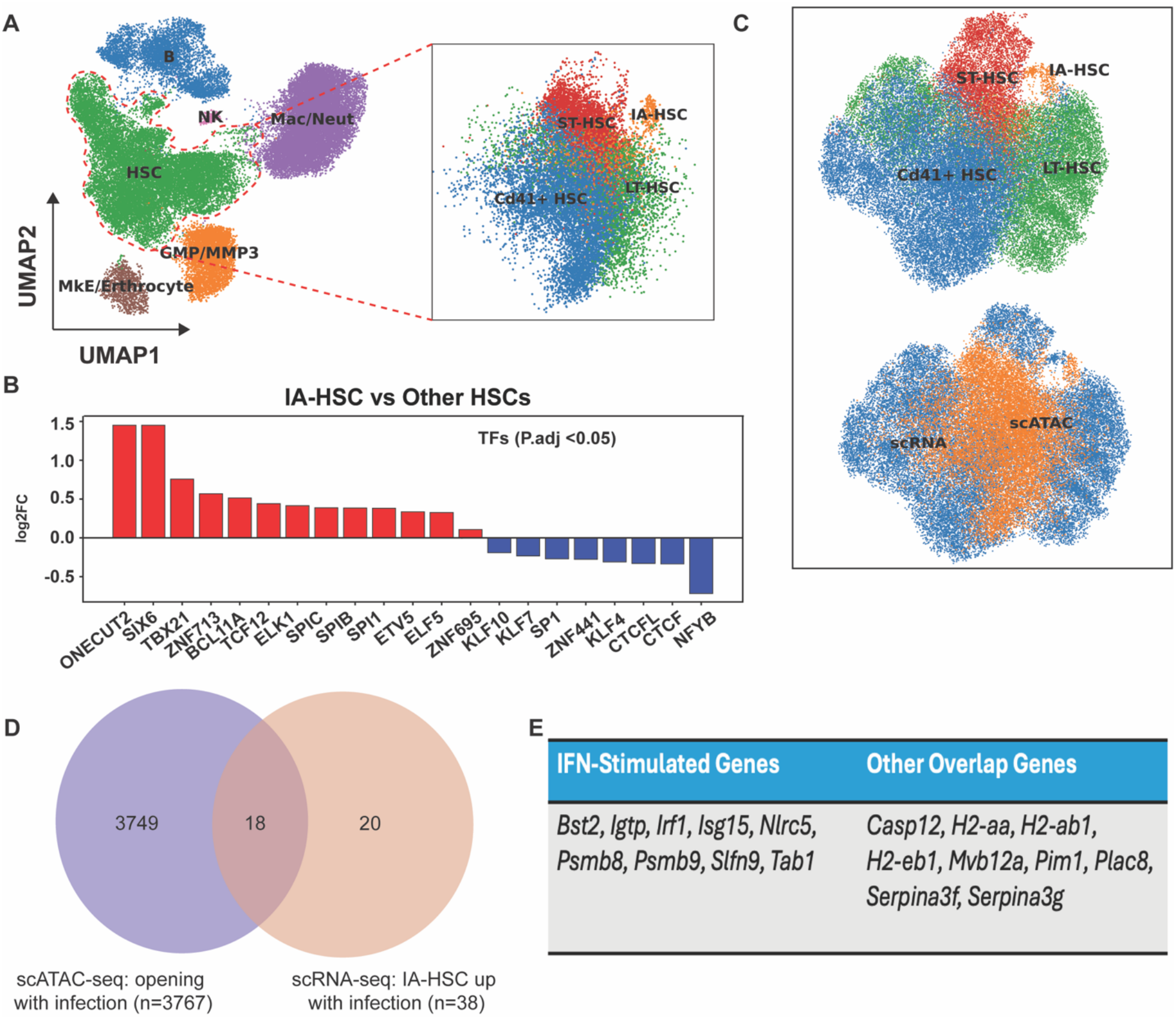
IA-HSCs exhibit a distinct epigenetic state. (A) UMAP plotting of single-cell ATAC sequencing (scATAC-seq) profile of sorted populations from *M. avium*-infected mice. (B) scATAC-seq transcription factor motif analysis of IA-HSCs versus all other HSC subsets, independent of infection status, identifies IA-HSC-specific regulatory factors and accessible chromatin regions. (C) Joint visualization of transcriptomic and chromatin-accessibility profiles demonstrates concordant clustering of IA-HSCs and highlights regulatory modules underlying their transcriptional state. The top plot shows HSC population clusters; the bottom plot shows the embedding of scRNA-seq (Blue) and scATAC-seq (Orange). (D-E) Overlap between genes with increased chromatin accessibility following *M. avium* infection identified by scATAC-seq (padj<0.1, log2FC>0.2) and genes upregulated in IA-HSCs by scRNA-seq (padj<0.05, log2FC>1). (D) Table of the overlapping genes in (E).

Differential chromatin accessibility analysis revealed a markedly restricted set of transcription factor motifs selectively enriched in IA-HSCs compared to other HSCs. Specifically, ETS family and immune-associated regulators (SPI1, SPIB, SPIC, ETV5, ELK1), as well as transcription factors linked to hematopoietic specification and lineage priming (BCL11A, TBX21, TCF12), showed enhanced chromatin accessibility in IA-HSCs (**Fig. 5B**). Pathway analysis of accessibility-associated genes further highlighted enrichment of cytokine and interleukin signaling programs in both IA-HSC identity and infection-induced remodeling (**Fig. S5A-B**). This suggests that IA-HSCs may adopt a specialized chromatin configuration that encodes long-term transcriptional memory of inflammatory exposure.

We next performed motif analysis of sc-ATACseq data comparing IA-HSCs from infected versus uninfected mice. This analysis identified 128 TF motifs with increased accessibility in IA-HSCs upon infection (P.adj <0.05) (**Fig. S5C**). As expected, many of these loci were associated with interferon-regulatory and inflammatory transcription factors, including multiple members of the IRF family (IRF1, IRF3, IRF7, IRF8, IRF9). Motifs corresponding to the CCAAT/enhancer-binding protein family, including CEBPA and CEBPB, also displayed increased accessibility (**Fig. S5C**), echoing the transcriptional data. *Cebpβ* has been previously reported to be essential in LPS-induced epigenetic memory in HSCs(*6*). Similarly, loci associated with NF-kB subunits (NFKB1 and NFKB2) were enriched for accessibility (**Fig. S5C**). Collectively, these patterns are consistent with infection-driven activation of interferon and inflammatory regulatory circuits, reflecting coordinated chromatin remodeling that may underlie persistent innate immune memory.

To link chromatin remodeling with transcriptional output, we compared genes associated with infection-induced accessibility gains in IA-HSCs with genes upregulated in infected IA-HSCs by scRNA-seq. Integration of scATAC-seq and scRNA-seq data revealed strong cross-modality alignment, with a significant overlap between infection-associated open chromatin regions and transcriptionally induced genes (**Fig. 5C**). Overlapping genes included multiple interferon-stimulated genes, such as *Bst2*, *Irf1*, *Isg15*, *Psmb8*, and *Psmb9*, as well as immune-regulatory genes involved in antigen presentation and inflammatory responses(*34*, *35*) (**Fig. 5D-E**). These findings link infection-induced chromatin accessibility changes to corresponding transcriptional programs and further support persistent activation of interferon-responsive immune pathways in IA-HSCs.

### IA-HSCs mirror human cell subsets that emerge after BCG vaccination or LPS challenge

Motivated by the distinctive epigenetic and transcriptomic features of IA-HSC, we sought to determine whether analogous populations exist in relevant human datasets. A recent human study by Sun et al. reported that BCG vaccination exerts profound and durable effects in human HSPCs, reprogramming them toward myelopoiesis and enhancing innate immune responses(*36*). In particular, that study identified expansion of specific myeloid-biased HSC subpopulations (c2) as well as c3, c4, and c7 populations by scRNA-seq upon BCG vaccination. These changes in human HSC subpopulations appear to support myeloid differentiation trajectories with downstream increases in CMP and GMP populations (*36*). To explore potential parallels, we integrated our scRNA-seq data from the mouse model with the Sun human dataset by performing a cross-species integration (**Fig. S6A**). First, we reproduced the c0-c9 clustering of human HSCs from the Sun dataset and integrated the data with our mouse data based on shared highly variable genes (**Fig. 6A**). Pairwise cell-type cosine similarities were computed from the learned latent embeddings. As expected, we saw significant associations between the most MPP-like C2 human populations and ST-HSCs. We observed a strong concordance between IA-HSCs and human CD34^+^ HSC subsets c4 and c7 from BCG-vaccinated healthy individuals, while correlation with the c3 subset was present but less prominent (**Fig. 6B**). At the gene level, transcriptional programs enriched in IA-HSCs were concordantly expressed in the human c3/c4/c7 populations, identifying shared gene modules across species (**Fig. 6D Fig. S6C**). A significant number of concordant genes were interferon-induced GTPases (**Fig. S6C**) that have been recurrently noted in our transcriptional analysis of IA-HSCs as well as epigenetic survey of conserved histone modifications in myeloid differentiation (e.g. GBP6)(*37*). Thus, whereas there was not an exclusive one-to-one concordance between human and mouse HSC subpopulations, IA-HSCs correlated most significantly with myeloid-biased human HSCs following BCG vaccination, with higher correlation than LT-HSCs or CD41+ HSCs.

**Figure 6.**
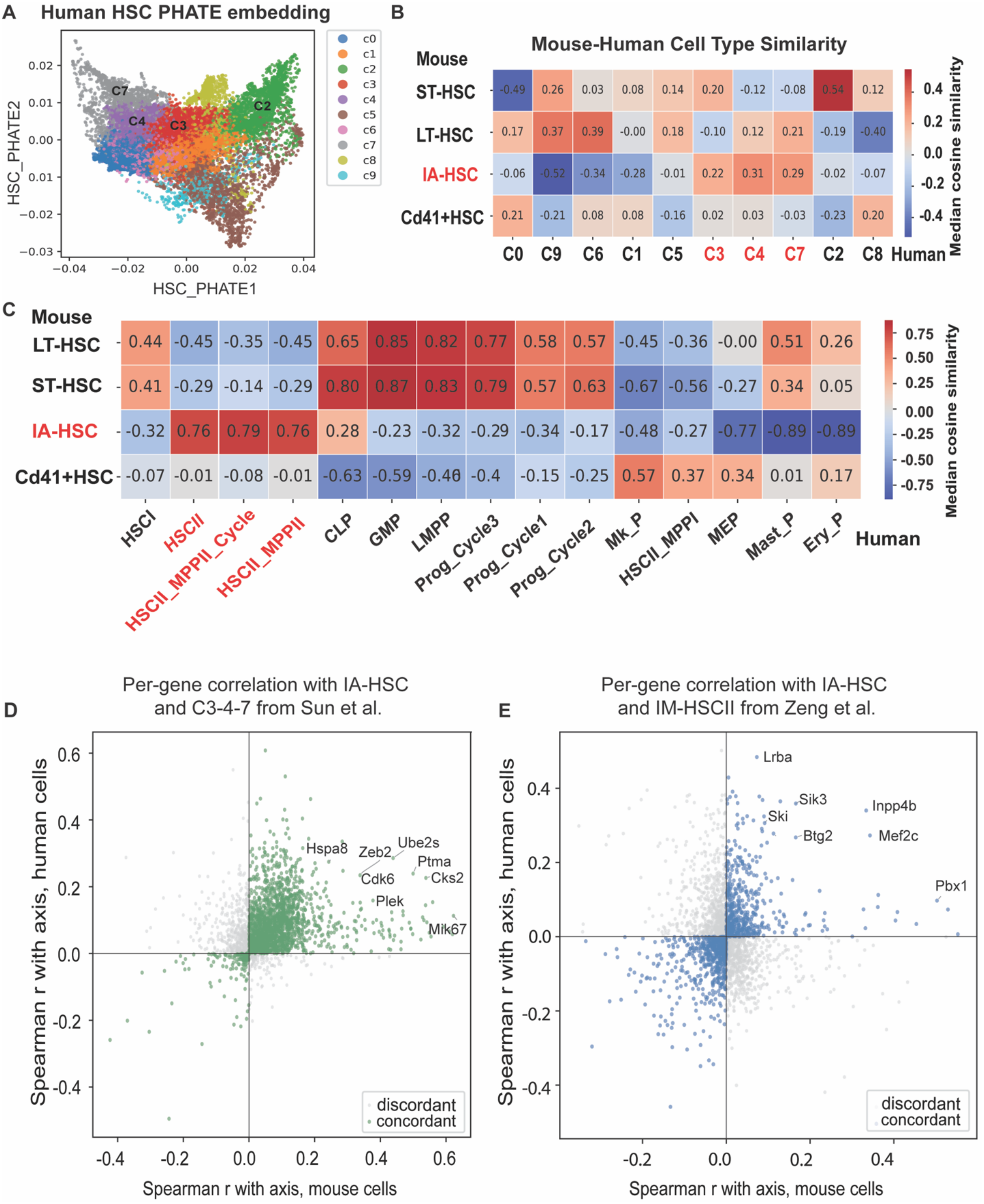
Cross-Species transcriptomic integration reveals human counterparts of IA-HSCs. (A) PHATE embedding of human HSCs from a BCG vaccinated dataset, showing myeloid-biased progenitor clusters C3, C4, C7. (B) SysVI integration of mouse scRNAseq after *M. avium* infection with a published human BCG vaccinated scRNAseq dataset(*36*). (C) SysVI integration of mouse scRNAseq after *M. avium* infection with a human TNF-α or LPS-stimulated scRNAseq dataset(*38*). (D) Per-gene correlation analysis comparing the IA-HSC transcriptional signature with human HSC clusters C3–C7 identified by Sun et al(*36*). The IA-HSC axis was defined as the difference between the mean latent positions of mouse IA-HSC and LT-HAS cells in the trained sysVI embedding space, normalized to unit length. (E) Per-gene correlation analysis comparing the IA-HSC transcriptional signature with human inflammatory memory-HSC II (IM-HSCII) identified by Zeng et al(*38*).

To further investigate the similarity of IA-HSCs to human HSCs after immune exposure, we compared IA-HSCs to human HSC-II/MPP-II subsets that emerge in human CD34+ xenograft models upon challenge with TNF-α or LPS, as recently reported by Zeng et al(*38*). Our comparison revealed a correlation between CD41+ megakaryocyte-biased murine HSCs and human megakaryocyte progenitors, consistent with known similar function. We observed a strong correlation between IA-HSCs and human CD34^+^ HSC subsets HSCII_MPPII and HSCII_MPPII_Cycling (**Fig. 6C**). Gene-level concordance analysis further demonstrated shared transcriptional programs between IA-HSCs and inflammatory HSCII populations, particularly immune signaling genes linked to IRF3 and IRF7 activation (**Fig. 6E, Fig. S6D**). Together, these findings suggest that IA-HSC may represent an immune-primed HSC population with myeloid differentiation bias that is conserved in mice and humans.

## Discussion

Children vaccinated with BCG exhibit broad protection against heterologous infections that cannot be explained by adaptive immune memory. Consistent with this, accumulating evidence demonstrates that hematopoietic stem and progenitor cells (HSPCs) from vaccinated or infected donors can transmit cross-protective immunity to naïve recipients, mediated by functionally reprogrammed innate immune progeny. This phenomenon, termed central trained immunity, has significant translational potential but has heretofore lacked a defined cellular reservoir.

HSPCs comprise a heterogeneous hierarchy of stem and progenitor populations, most of which persist only transiently after transplantation, implicating LT-HSCs as the most plausible source of durable innate immune memory(*6*, *37*, *39*). However, we previously showed that purified *M. avium*-trained LT-HSCs alone were insufficient to confer protection, suggesting that central trained immunity may be enriched in a distinct subpopulation(*7*). Here, using a stringent chimeric transplantation system, we identify IA-HSCs as the cellular source of central trained immunity. This finding provides a mechanistic foundation for elucidating the molecular pathways governing innate immune memory and for enabling future translational applications.

Transplantation of IA-HSCs alone conferred protection against secondary *M. avium* infection for up to sixteen weeks, highlighting the long-lasting effects of IA-HSCs. Since recipient mice showed no signs of infection, these transplant experiments clearly indicate that immune protection was not a result of persistent immune priming but instead represent a trained state. Macrophages derived from trained IA-HSCs displayed enhanced metabolic activity and bacterial killing compared with those derived from untrained cells and trained HSPCs, excluding IA-HSCs (non-IA-HSCs). These data establish that IA-HSCs are the critical component of HSPCs that encode durable innate immune memory and propagate it to downstream myeloid progeny. The discovery of IA-HSC offers an opportunity to dissect how metabolic and epigenetic programs acquired during immune training shape future lineage output and function.

Immunologic memory has long been considered the domain of adaptive immune cells. Indeed, careful scientists wonder if enhanced immune protection in mice transplanted with trained HSPCs is an artifact of pathogen or antigen transfer that results in improved adaptive immunity. We addressed this by employing immunologically distinct training and challenge agents and by demonstrating robust protection following adoptive transfer of small numbers of IA-HSCs into Rag1-deficient recipients lacking T and B cells. These findings demonstrate that IA-HSC–mediated protection is independent of adaptive immunity.

IA-HSCs were induced by diverse inflammatory stimuli, including *M. avium*, BCG, β-glucan, and low-dose LPS, which has been shown to induce trained immunity(*40*). More excitingly, IA-HSCs induced by β-glucan and LPS cross-protect against *M. avium* infection. These data indicate that IA-HSCs are a generalized population with powerful cross-protective effects. In contrast, IA-HSC expansion was not seen in mice two days after influenza A virus H1N1 infection, revealing specificity in the inflammatory signals or their timing that promote IA-HSC emergence. Both human and murine HSCs express TLRs, NOD, RIG-1-like receptors, and STING/GAS that can directly interact with diverse infectious stimuli(*37*, *41*, *42*). LPS signals primarily through TLR4, activating both MyD88-dependent and TRIF-dependent pathways, converging on NF-kB and MAPK activation(*43*). β-glucan engages Dectin-1 and cooperates with TLR2, signaling through Syk/CARD9 pathways to similarly activate NF-kB and MAPK cascades(*44–46*). *M. avium* signals predominantly via TLR2, which also utilizes the MyD88-dependent pathway(*47*, *48*). Cooperative interactions between Dectin-1 and TLR2 have been shown to enhance cytokine responses during *M. avium* and fungal infections(*49*). Collectively, these pathways suggest that IA-HSC induction involves convergence of NF-kB and MAPK activation. In contast, IA-HSCs were not induced in our acute Influenza A virus H1N1. Of note, the influenza infection was only conducted over a period of two days, as morbidity is high by one week into infection. Therefore, the period of training prior to assessment of the bone marrow may have been too brief to elicit IA-HSCs. In addition, the primary sensors of H1N1 are TLR7/8 and RIG-I(*50*, *51*), receptors that lead predominantly to MyD88- and MAVS-dependent type I/III interferon production rather than a type II interferon response(*52–54*). Since type I interferons are known to suppress trained immunity(*55*), this provides a plausible explanation for the absence of IA-HSC induction. Consistent with this, our data show that IA-HSCs can be induced by recombinant IFN-γ alone, while multi-omics data indicate that IA-HSCs are enriched in type II interferon signaling pathways, suggesting that IFN-γ-driven programs may be critical for their emergence and consistent with prior reports regarding the important role of IFN-γ in central trained immunity(*3*).

A key question raised by our findings is whether IA-HSC expansion reflects epigenetic training or clonal selection. Whereas trained immunity involves epigenetic reprogramming that enhances responsiveness without genetic alteration, clonal selection implies preferential survival and expansion of preexisting subsets with intrinsic fitness advantages(*56*). The inflammation-driven expansion of IA-HSCs parallels clonal hematopoiesis (CH), in which somatic mutations confer a selective advantage through inflammation, suggesting that similar selective pressures may operate(*42*). Thus, IA-HSC emergence could reflect selection of a preexisting subset or, alternatively, de novo epigenetic reprogramming induced by microbial and inflammatory cues that generates a stable, functionally distinct population.

Single-cell transition trajectory and BrdU studies indicate that IA-HSCs exist at low frequency at baseline and divide rapidly upon infection, expanding in number. Superior repopulating capacity upon secondary transplantation compared with canonical LT-HSCs and mitochondrial morphology analysis suggest that IA-HSCs exhibit greater resistance to mitochondrial stress, supporting their enhanced resilience and long-lasting functionality. This is unexpected given that cell division and inflammatory activation is typically not compatible with long-lasting functionality in the stem cell compartment(*57*). Future studies will be needed to resolve this apparent contradiction. Moreover, multi-omics profiling reveals that IA-HSCs originate from LT-HSCs but are epigenetically and transcriptionally distinct from other HSC populations. Further studies, including lineage-tracing approaches, single-cell epigenomic profiling, and clonal dynamics studies, will be required to clarify whether IA-HSCs represent a stable, genetically defined entity or a transient, environmentally induced state. Understanding the origins of IA-HSCs will have important implications for therapeutic applications harnessing trained immunity while minimizing the risks associated with induction of tolerance, clonal hematopoiesis, or hematological malignancy. BCG vaccination and LPS-induced inflammatory stimulation in human bone marrow both induce transcriptionally similar HSC populations, suggesting that IA-HSC–like programs are conserved across inflammatory contexts and species(*36*, *38*).

Our study has a number of limitations. The minimum number of IA-HSCs required to provide in vivo protection remains unknown and will require further studies. Furthermore, the exact dose and timing of induction agents needed to induce IA-HSCs expansion remain unclear. Future studies may also elucidate the limits of IA-HSC persistence after induction. Finally, the mechanistic determinants of whether training agents such as LPS result in innate immune training versus tolerance remain poorly understood. Whether IA-HSCs arise in the setting of LPS-induced tolerance and their role in this phenotype remain unclear.

Importantly, we identify IA-HSCs as a unique, durable population that serves as the cellular source of central trained immunity, resolving a central question in the trained immunity field. IA-HSCs arise from LT-HSCs, are inducible by diverse inflammatory stimuli, and persist long after immune challenge, transmitting transferable memory-like programs to downstream progeny independent of infection dose or frequency. These findings establish that innate immune memory is encoded at the level of the hematopoietic stem cell, defining the stem cell origins of central trained immunity and providing a framework for leveraging IA-HSCs in infection control, vaccine optimization, and immune reprogramming therapies.

## ACKNOWLEDGEMENTS

We thank Effa Longe, Cher Sha, Daniel E. Kennedy, Frieda Zimmer, Belinda V. Candra, and Scott S. Koh for technical assistance. We thank Guantong Qi for assistance with single-cell RNA-seq data analysis. Figures were created using BioRender. We acknowledge the use of Microsoft Copilot as a language-editing tool to improve grammar and clarity. Copilot did not contribute to experimental design, data analysis, interpretation, or scientific conclusions, which are solely the responsibility of the authors.

## Author contributions

Conceptualization: R.C., K.Y.K.

Methodology: R.C., B.A.M., B.N.K., A.T., A.M., K.A.M.

Investigation: R.C., B.T., A.T., A.M., K.A.M., S.R.

Bioinformatics analysis: H.C., Z.Y.

Formal analysis: R.C., B.A.M., H.C., Z.Y., B.T.

Visualization: R.C., H.T., C.M.

Resources: K.Y.K., K.I.

Supervision: K.Y.K.

Writing—original draft: R.C., K.Y.K.

Writing—review and editing: R.C., K.A.M., B.A.M., H.C., K.Y.K.

Funding acquisition: K.Y.K., K.I.

## Data and materials availability

Bulk RNA seq: GEO: GSE316805

URL: https://www.ncbi.nlm.nih.gov/geo/query/acc.cgi?acc=GSE316805

Single-cell RNA-seq: GSE197407

Single-cell ATAC-seq: GSE280820

Code: https://github.com/huchen-bcm/IAHSC-single-cell

## Materials and methods

### Experimental model details

#### Mice

For trained immunity transplant experiments we used 8-12-week-old wild-type C57BL/6 (CD45.2) and C57BL/6.SJL (CD45.1) mice. *Rag1^-/-^* mice (8-9 weeks old) were obtained from Dr. Cintia S. De Paiva’s laboratory at Baylor College of Medicine. Both sexes were used with equal ratios across experimental groups. All mice were housed in an AALAC-accredited, specific pathogen-free animal facility at Baylor College of Medicine. All procedures were approved by the Baylor College of Medicine Institutional Animal Care and Use Committee (IACUC) under protocol AN-4802.

#### *In vivo* infections and immune stimuli

*Mycobacterium avium* (strain SmT2151) and BCG (strain TICE) kindly provided by Dr. Andrew DiNardo were titered by growth on Middlebrook agar as previously described(*59*). Mice were infected with 2 × 10^6^ colony-forming units (CFU) *M. avium* or 1 × 10^6^ CFU BCG intravenously (IV) under isoflurane anesthesia and observed for 4 weeks. H1N1 PR8 virus stocks were provided by Dr. Silke Paust. Viral titers were determined via plaque assay, and median lethal dose (LD50) was calculated using mice of the same genotype, age, and sex. Mice were infected intranasally with 10-15 pfu under isoflurane anesthesia, monitored daily for 2 days, and euthanized thereafter. β-glucan (40mg/kg) and LPS (1mg/kg) were administered intraperitoneally at 28 days and 2 days prior to euthanasia, respectively. IFN-γ was administered IV at a dose of 500ng for one or seven consecutive days.

#### Chimeric mouse generation

CD45.2 donor mice were infected IV with 2 × 10^6^ CFU of *M. avium* as described above. Four weeks post-infection, whole bone marrow was harvested from tibias, femurs, and hips. Hematopoietic stem and progenitor cells (HSPCs) were enriched using RBC lysis and magnetic cKit beads (Miltenyi) and treated with clarithromycin during processing. For transplantation, 2 × 10^5^ cKit^+^ cells from infected or naïve donors were injected IV together with 2 × 10^5^ whole bone marrow (WBM) cells into lethally irradiated recipients (10.5 Gy split dose). Engraftment was assessed by retro-orbital bleeding every 4 weeks, and recipients were challenged with 2 × 10^6^ CFU *M. avium* or left unchallenged at twelve weeks post-transplantation. One month after re-challenge, bone marrow was isolated for the generation of bone marrow-derived macrophages (BMDMs).

For infection-activated hematopoietic stem cell (IA-HSC) transplant, IA-HSCs were isolated from *M. avium*-, β-glucan-, or LPS-treated CD45.2 donors using cKit enrichment followed by fluorescence-activated cell sorting (FACS) sorting of Lin^-^ cKit^+^Sca1^+^CD24a^+^CD81^+^CD9^+^ cells (SONY cell sorter SH800 or BD Aria Fusion). IA-HSCs ranging in number from 10 to 3000, together with 2 × 10^5^ WBM cells, were transplanted into 6–8-week-old CD45.1 recipients.

For the *Rag1^-/-^* transplant, WT CD45.1 donors were challenged with 1 × 10^6^ CFU BCG. Lin^-^cKit^+^ cells were enriched and sorted and then transplanted into 8-9-week-old CD45.2 *Rag1^-/-^* recipients following a split dose of 8 Gy irradiation.

### Method details

#### Flow cytometry

WBM cells were isolated from tibias, femurs, and hips. After RBC lysis, cells were stained with antibody cocktails (1:100 dilution) for 30 minutes at 4℃, protected from light. For cKit enrichment, cKit (CD117) micro-magnetic beads and manual columns or AutoMACs were used (Miltenyi, Germany). After enrichment, the cKit+ fraction was incubated with the desired antibody cocktail for 30 minutes at 4℃ in the dark. Cell sorting was performed on BD Aria Fusion (BD Bioscience, San Jose, CA) or SONY Sorter SH800 (SONY Biotechnology), and analysis was performed on an LSR Fortessa (BD Bioscience, San Jose, CA). Antibodies used in flow cytometry are listed in the key sources table. Flow cytometric analysis was performed by using FlowJo (BD Bioscience, San Jose, CA).

#### Bacterial colony-forming units (CFU) quantification

Spleens from naïve or infected mice were harvested and weighed prior to being divided for CFU counting. Spleen segments were re-weighed, crushed, and processed into single-cell suspensions in HBSS (2% FBS, 1% HEPES). Samples were serially diluted in sterile water and plated in duplicate on 7H10 Middlebrook agar plates supplemented with 10% ODAC enrichment (BD) as previously described(*60*). Plates were incubated at 37℃ for 7-10 days prior to colony counting. Plates with 30-250 colonies were used for the calculation of bacterial CFU per gram of spleen.

#### Cytokine Analysis

Peripheral blood was collected via cardiac puncture, and serum was separated through centrifugation using BD microcontainer tubes. Processed serum was stored at −80℃ until further use. Serum samples were aliquot into 200ul before shipping for cytokines measurement. Cytokine profiling was performed by Eve Technologies (Calgary, Canada). The assessment for murine serum was Mouse Cytokine/Chemokine Array 31-Plex (MD31). Mouse Cytokine Array Proinflammatory Focused 10-Plex (MDF10) was used for BMDM supernatants. Mouse Cytokine/Chemokine Focused 14-plex Discovery Assay (MDF14) was used to detect cytokines in mouse serum after β-glucan treatment. The concentrations of each cytokine were determined based on standard curves that generated by Eve Technologies.

#### Generation of Bone marrow derived macrophages (BMDMs) from donor-derived Lin^-^cKit^+^ cells (LK) cells

For the generation of BMDMs from donor-derived LK cells, WBM was isolated from tibias, femurs, and hip bones of recipients by crushing. WBM cells were filtered and resuspended in HBSS containing 2% FBS and 1% HEPES, and centrifuged. RBC lysis was performed using 1X RBC lysis (Biolegend) for 5 minutes at room temperature. After washing, cells were enriched for cKit (CD117) using magnetic antibody (Miltenyi Biotec) labeling on ice for 30 minutes. Then the cells were washed with running buffer and filtered into new conical tubes and separated by manual magnetic antibody cell separation columns (MACS, Miltenyi). cKit-positive separation was incubated with antibody staining cocktails for flow sorting. Donor-derived (CD45.2) Lin-cKit+ cells were isolated via FACS on a Sony Sorter SH800. The sorted cells were seeded at 5 ×10^5^ cells per well in six-well cell culture plates with DMEM media (Dulbecco’s Modified Eagle Medium with F12 Glutamax, 10% Fetal Bovine Serum, 10% Penicillin and Streptomycin). Cells were treated with murine macrophage-colony stimulating factor (M-CSF, Peprotech, 50ng/ml) and murine interleukin-3 (IL-3, Peprotech, 50ng/ml) for the first 5 days. Cells were split and supplemented with additional media and cytokines every other day or every second day depending on the cell density to facilitate expansion. After the first 5 days, cells were treated only with M-CSF for additional days to mature. The cells were maintained at 37℃ and 5% CO_2_ incubators. Cultures were washed three times with sterile 1X PBS and dissociated by Cellstripper buffer (Corning). The cellular phenotype (CD11b+, F4/80+) was confirmed by flow cytometry. Cells were seeded for further functionality analysis.

#### BMDM *M. avium* killing assay

Purified BMDMs were seeded in supplemented DMEM media without antibiotics at 2 ×10^5^ cell/ml/well in 24-well plates. The following day, cells were either left untreated or infected with *M. avium* at a multiplicity of infection (MOI) of 1. Cells were incubated with *M. avium* for 4 hours (protocol modified from Kaufman et al, 2018). Subsequently, the supernatants were collected for further measurement, and cells were washed 3X with sterile 1X PBS and incubated in supplemented DMEM media without antibiotics. CFUs were enumerated at 4 hours, day 5 post-infection. Cells were detached from the wells by using Cellstripper buffer (Corning) and counted by Cellometer (Auto 2000, Nexcelom). Then the cells were spun at 800g for 5 minutes and lysed with sterile deionized water for CFU plating and counting as described above.

#### BMDM Seahorse metabolic assays

Purified BMDMs were harvested and centrifuged (1200 rpm, 5 minutes, 4℃) and resuspended in supplemented DMEM media. The cell concentration was determined by Cellometer (Auto 2000, Nexcelom). Cells were seeded in an Agilent Seahorse XFp 96-well plate at 7×10^4^ cells/well and incubated at 37℃, and 5% CO_2_ overnight allow adherence. Sensor cartridges were hydrated with 200ul ultrapure water and incubated in a non-CO_2_ incubator at 37℃ overnight. On assay day, cells were washed with 200ul seahorse basal media (Agilent Technologies) supplemented with 25mM glucose (Agilent Technologies), 2mM Na-Pyruvate (Agilent Technologies), and 2mM L-glutamine (Agilent Technologies) three times. Subsequently, the cell plates were replaced by 175ul supplemented basal media and incubated in non-CO_2_ incubators at 37℃ for one hour before loading to the Seahorse XFp analyzer. Sensor cartridge hydrated butter was replaced by 200 ul Agilent calibration buffer and incubated in non-CO_2_ incubators at 37℃ for one hour before loading to the Seahorse XFp analyzer. Drugs in the Mito stress test kit were dissolved in supplemented basal media at a concentration of 1.5 μM Oligomycin, 0.75 μM FCCP, and 0.5 μM AA/Rotenone. Mitochondrial function was assessed on the Seahorse XFp analyzer in real time following the programmed instructions according to the manufacturer’s instructions. Specific parameters were calculated following the manufacturer’s protocol.

#### Mitochondria morphology immunostaining

Immunostaining and subsequent image acquisition and 3D reconstruction were performed as previously described (*61*, *62*). Briefly, sorted HSCs were resuspended in 20 µL of StemSpan™ SFEM II medium (STEMCELL Technologies) supplemented with 50 ng/mL mouse stem cell factor (PeproTech) and 50 ng/mL mouse thrombopoietin (PeproTech). The cell suspension was seeded onto RetroNectin (Takara Bio)-coated Nunc™ Lab-Tek™ II Chamber Slides (Thermo Fisher Scientific) and incubated for 1 h at 37°C with 5% CO₂ to allow cell attachment. After fixation with 4% paraformaldehyde (Santa Cruz Biotechnology) for 10 min at room temperature, the samples were blocked and permeabilized in PBS containing 2% bovine serum albumin (Roche) and 0.01% Triton™ X-100 (Fisher BioReagents) for 60 min at room temperature. Subsequently, the samples were incubated overnight at 4°C with a mouse monoclonal anti-TOMM20 (Abnova) diluted 1:100, followed by incubation with a donkey anti-mouse IgG (H+L) Alexa Fluor™ 546-conjugated secondary antibody (Thermo Fisher Scientific) diluted 1:1000 for 60 min at room temperature. Nuclei were counterstained and mounted with VECTASHIELD antifade mounting medium with DAPI (Vector Laboratories).

#### Proliferation BrdU assay

Cell populations of interest were assessed for proliferation using bromodeoxyuridine (BrdU) incorporation. Mice received an intraperitoneal injection of 100 μl BrdU solution (10mg/ml) 24 hours prior to euthanasia. Whole bone marrow cells were harvested from two tibias per mouse, followed by RBC lysis. The remaining cells were incubated with the appropriate antibody cocktails for surface marker staining. BrdU incorporation was evaluated using the BD Pharmingen APC BrdU flow kit (BD Pharmingen), according to the manufacturer’s instructions.

#### Extreme limiting dilution transplants

Extreme limiting dilution transplants were performed by injecting 10, 100, 300, or 1500 CD45.2 IA-HSCs in parallel with 30, 300, 2000, or 10,000 trained ckit^+^ cells along with 2×10^5^ CD45.1 whole bone marrow rescue cells into lethally irradiated recipients. Each group consisted of 9-11 mice. CD45.2 whole bone marrow (WBM) engraftment was assessed at 6-weeks and 12-weeks post-transplantation. Stem cell frequency was calculated using Extreme Limiting Dilution Analysis (ELDA) as described by Hu and Smyth (2009)(*20*). Mice with less than 1% contribution to B-, M-, and T-cell lineages were classified as non-responders.

#### Bulk RNA-sequencing of IA-HSCs and LT-HSCs

CD45.2 mice were infected with 2×10^6^ CFU *M. avium* for 4 weeks before bone marrow isolation. Isolated bone marrow was collected and pooled by sample groups. The cells were RBC lysed, cKit enriched, and incubated with desired antibody cocktails as previously described. IA-HSCs (Lin^-^cKit^+^Sca1^+^CD24a^+^CD81^+^CD9^+^) and SLAM HSCs (Lin^-^cKit^+^ CD150^+^CD48^-^CD34^-^) were sorted with FACS on BD Aria Fusion (BD Bioscience, San Jose, CA) into lysis buffer directly for RNA isolation. RNA was extracted using RNeasy micro-Kit (Qiagen). Sequencing was done on Illumina NovaSeq X Plus (PE150) from Novogene (target: 40 million reads/sample).

#### Single-cell RNA-seq library generation

CD45.2 mice were infected with 2×10^6^ CFU *M. avium* for 4 weeks before bone marrow isolation. Isolated bone marrow was collected and pooled by sample groups. The cells were RBC lysed, cKit enriched, and incubated with desired antibody cocktails as previously described. Experimental samples were stained with the desired antibody cocktails (see Supplementary Table 1). Cell sorting was done on a BD FACS Aria cell sorter. The cell types were isolated according to the phenotypic definitions listed in the table.

The cellular purity and count of each sample were confirmed before pooling for submission to the BCM Single Cell Core. 2×10^4^-5×10^4^ sorted cells were pooled, and the final concentration is roughly 7200 cells/μl. Samples were loaded into the Chromium controller system and generated 10X scRNA seq barcode libraries for each sample. Bioanalyzer (Agilent, Santa Clara, CA) was used for quality control. NovaSeq was used for sequencing at BCM Genomic and RNA Profiling Core (target depth: 300 million reads/sample)

#### Single-cell ATAC-Sequencing library generation and sequencing

The same cell populations were processed similarly to scRNA seq processing described above. Cells were counted and combined in equal ratios based on live/dead counts post-sort at roughly 5×10^4^ cells. Nuclei were isolated and prepared for sequencing. Samples were loaded onto the Chromium controller system to generate 10X scATAC-seq libraries. Bioanalyzer (Agilent, Santa Clara, CA) was used for quality control. Library preparation was processed at the BCM Single Cell and Genetics core.

### Statistical analysis and bioinformatics

#### Statistical analysis

Statistical analyses were performed using Graphpad Prism (version 10.4.1). All data points were screened for outliers using the ROUT method with a false discovery rate of less than 5%. Normality and lognormality were assessed using the Shapiro-Wilk test.

For comparison between two groups, either two-tailed unpaired t-tests with Welch’s corrections or non-parametric tests were applied, depending on the distribution. For comparisons involving three or more groups, ordinary one-way ANOVAs or Kruskal-Wallis test with Tukey’s multiple comparisons (depends on the distribution) or Two-way ANOVA were used as indicated on figure legends. Statistical significance was determined based on the corresponding statistical test and represented as follows: *p≤0.05, **p≤0.01, ***p≤0.001, ****p≤0.0001.

#### Confocal imaging and image analysis

Images were acquired using a Leica STELLARIS 8 confocal microscope (Leica Microsystems) built on a DMI8-CS inverted microscope platform with an HC PL APO CS2 63×/1.40 NA oil immersion objective and hybrid detectors. Imaging was performed with a pinhole of 1 Airy unit, zoom 2, and line averaging of 3×. Z-stacks were collected with voxel dimensions of 0.090 × 0.090 × 0.202 µm (X–Y–Z) and excitation at 405 nm (DAPI) and 557 nm (Alexa Fluor 546) in line-sequential mode (two sequences), with detection bandwidths of 430–562 nm for DAPI and 562–722 nm for Alexa Fluor 546. Images were recorded using Leica LAS X (version 4.6.1.27508; Leica Microsystems). The acquired images were cropped into individual single-cell images using Fiji (ImageJ version 2.16.0/1.54p, Java version 1.8.0_322, 64-bit) (*63*), and converted to ICS format. Deconvolution of the resulting Z-stacks was performed using the Richardson–Lucy algorithm with a theoretical point spread function (PSF) implemented in Huygens™ Essential (version 25.04; Scientific Volume Imaging)(*64*). 3D surface-rendered images were generated using Imaris (version 7.4.2; Bitplane). Mitochondria were segmented by intensity-based surface rendering of the TOMM20 signal, and quantitative parameters (object number and total volume) were extracted from the rendered surfaces.

#### Bulk RNA-seq analysis

Raw sequencing reads were processed using the nf-core/rnaseq pipeline (v3.18.0), which implements standardized quality control, alignment, and quantification workflows(*65*). The pipeline was executed using containerized software environments to ensure reproducibility. Reads were aligned to the mouse reference genome (GRCm39) using STAR (v2.6.1d)(*66*). Transcript abundance was quantified using Salmon (v1.10.3) based on aligned reads, and gene-level counts were summarized from transcript-level estimates for downstream analysis(*67*). Differential expression analysis was performed in R (v4.4.3) using DESeq2 (v1.42.1)(*68*). Genes were retained if they had ≥10 counts in at least 3 samples prior to analysis. P values were adjusted for multiple testing using the Benjamini–Hochberg method, and genes with an adjusted P value ≤0.05 were considered significantly differentially expressed. For visualization, a log2 fold change threshold of 0.5 was applied in the volcano plot. Over-representation analysis was performed using clusterProfiler (v4.10.1)(*69*) and the Gene Ontology database. Enrichment results with adjusted P value ≤0.05 were considered significant.

#### scRNA-seq data preprocessing

Gene-level UMI count matrices were generated for each sample using Cell Ranger(v8.0.0) with the mouse reference genome mm10 and gene annotation refdata-gex-mm10-2020-A (available from 10x Genomics)(*70*). For each sample, EmptyDrops available through DropletUtils (V1.22.0) was applied to identify and remove empty droplets (UMI counts < 500 and FDR < 0.05)(*71*). Doublets were detected using Scrublet with default parameters, and cells with more than 20% mitochondrial (mtDNA) UMI counts were excluded(*72*, *73*). Each sample was then manually reviewed, and sample-specific thresholds were applied to further refine the selection of high-quality cells for downstream analysis.

High-quality count matrices were converted to AnnData objects and analyzed using the Scanpy (v1.11) workflow(*74*). Raw UMI counts were normalized and log-transformed. Total UMI counts and mitochondrial UMI percentages were regressed out, followed by Z-score scaling of gene expression values. Highly variable genes were selected and used for principal component analysis (PCA). Batch-aware data integration was performed using Harmony, after which a neighborhood graph was constructed, and low-dimensional embeddings were generated using Uniform Manifold Approximation and Projection (UMAP)(*75*, *76*). Cell clusters were identified using the graph-based Leiden clustering algorithm (v0.10.2)(*77*).

Seven major cell types were annotated based on the expression of canonical marker genes. Specifically, Car1, Klf1, and Ermap were used to identify erythrocytes/MkE; Adgre1, Ly6c2, Pid1, and Clec4a3 for macrophages and monocytes; Kit, Procr, Pf4, and Meis1 for hematopoietic stem cells (HSCs); Ctsg, Mpo, Elane, and Cd48 for MPP3 and GMP; Klrk1, Ncr1, and Klrb1c for NKT and NK cells; Cd19 and Cd79a for B cells; and Lcn2, Cd177, Plbd1, and Hdc for neutrophils.

Within the HSC compartment, four sub-classes were further resolved: long-term HSCs (LT-HSC), short-term HSCs (ST-HSC), CD41⁺ HSCs, and inflammatory-activated HSCs (IA-HSC). These subtypes were defined using Procr for LT-HSCs, Ctsg and Cpa3 for ST-HSCs, Itga2b (Cd41) for CD41⁺ HSCs, and Ebf1 and Bach2 for IA-HSCs.

#### scRNA-seq analysis

Differential gene expression analysis was performed using the rank_genes_groups function in Scanpy to identify genes differentially expressed in IA-HSCs from infected samples compared to naïve controls. Genes with a log2 fold change greater than 1 and a p-value less than 0.05 were considered significant. These significant genes were subsequently analyzed using Enrichr to identify over-represented Gene Ontology (GO) biological process terms(*78*).

Pseudobulk profiles were generated from single-cell RNA-seq data by summing raw UMI counts across cells within each sample. The resulting profiles were normalized to counts per million and log2-transformed. Selected immune pathways were scored for each profile using GSVA, and the scores were averaged across mice within each group(*79*).

Regulon analysis was performed using the SCENIC workflow implemented in the Omicverse package to infer regulon activities across HSC subclasses(*80*). To reduce computational cost, each HSC subclass was down-sampled to a maximum of 500 cells when the number of cells exceeded this threshold.

For RNA velocity analysis, spliced and unspliced UMI counts were generated for each gene in each cell using Velocyto(*81*). Count matrices were library-size normalized and log-transformed. Highly variable genes were selected to compute principal components, which were subsequently used for velocity estimation. RNA velocity and first- and second-order moments were computed using the dynamical model. Transition probabilities were inferred using the Velocity Kernel implemented in CellRank2(*82*). In parallel, a connectivity-based transition matrix was inferred using the Connectivity Kernel based on the same neighborhood graph. The final transition matrix was constructed as a weighted combination of 70% velocity-based and 30% connectivity-based transition probabilities.

#### scATAC preprocessing

Single-cell ATAC-seq data were processed using cellranger-atac (v2.1.0) with the mouse reference genome mm10 and gene annotation refdata-cellranger-arc-mm10-2020-A-2.0.0(*83*).

Downstream processing and analysis were performed using SnapATAC2(*84*). For quality control, transcription start site (TSS) enrichment scores were computed, and cells were filtered using the following thresholds: minimum total fragment counts of 1,000, minimum TSS enrichment score of 10, and maximum total fragment counts of 100,000. Doublets were identified and removed using Scrublet.

Batch effects were corrected using Harmony. Gene activity matrices were inferred using SnapATAC2, and cell types were annotated based on the same marker gene sets used for scRNA-seq cell type annotation to ensure consistency across modalities. Finally, scRNA-seq and scATAC-seq datasets were integrated using scANVI to further validate and refine the identification of HSC subclasses(*85*, *86*).

#### scATAC analysis

For scATAC-seq analysis, peak calling was performed using MACS2(*87*). Motif enrichment analysis was subsequently conducted using SnapATAC2 to infer transcription factor binding motifs associated with accessible chromatin regions. Peaks were linked to nearby protein-coding genes (±100 kb) using snapATAC2’s init_network_from_annotation function. The resulting gene lists for each comparison’s opening peaks were tested for pathway enrichment against the Reactome_Pathways_2024 gene set library using Enrichr(78).

#### Human data validation

Human data validation was performed using two publicly available human hematopoietic single-cell RNA-seq datasets. For the first dataset, data were obtained from the BCG vaccination study (GEO: GSE248730), and HSC subclass annotations were obtained from the original publication (*36*). To enable cross-species integration, human genes were mapped to mouse orthologs. Both datasets were normalized and long-transformed separately, and 5,000 highly variable genes (HVG) were identified in each dataset. The 2,526 HVGs shared between species were used for integration with sysVI, using 50 latent variables(*88*).A neighborhood graph was then constructed from the integrated latent space with n_neighbors = 30. Pairwise cell-type similarity was calculated using cosine similarity of the 50 latent embeddings.

For the second dataset, data were obtained from a human hematopoietic study(*38*). The dataset was processed using the same workflow. In this analysis, 2,509 shared HVGs were used for sysVI integration with 100 latent variables. Pairwise cell-type similarity was calculated using the first 20 latent embeddings.

To identify genes shared between mouse IA-HSCs and their human counterparts, we defined the IA-HSC axis as the difference between the mean latent-space positions of mouse IA-HSC and LT-HSC cells in the trained sysVI embedding space, normalized to unit length. Spearman correlations between raw gene expression and cell projections onto the axis were calculated separately for mouse and human cells. Genes were retained if their correlations had the same sign and an absolute value greater than 0.05 in both species. Reactome pathway enrichment was performed on the resulting gene list using Enrichr and the Reactome_Pathways_2024 library. Enriched pathways were retained if they contained fewer than 100 annotated genes and had an FDR < 0.05.

---

**Figure S1. Related to Figure 1.**
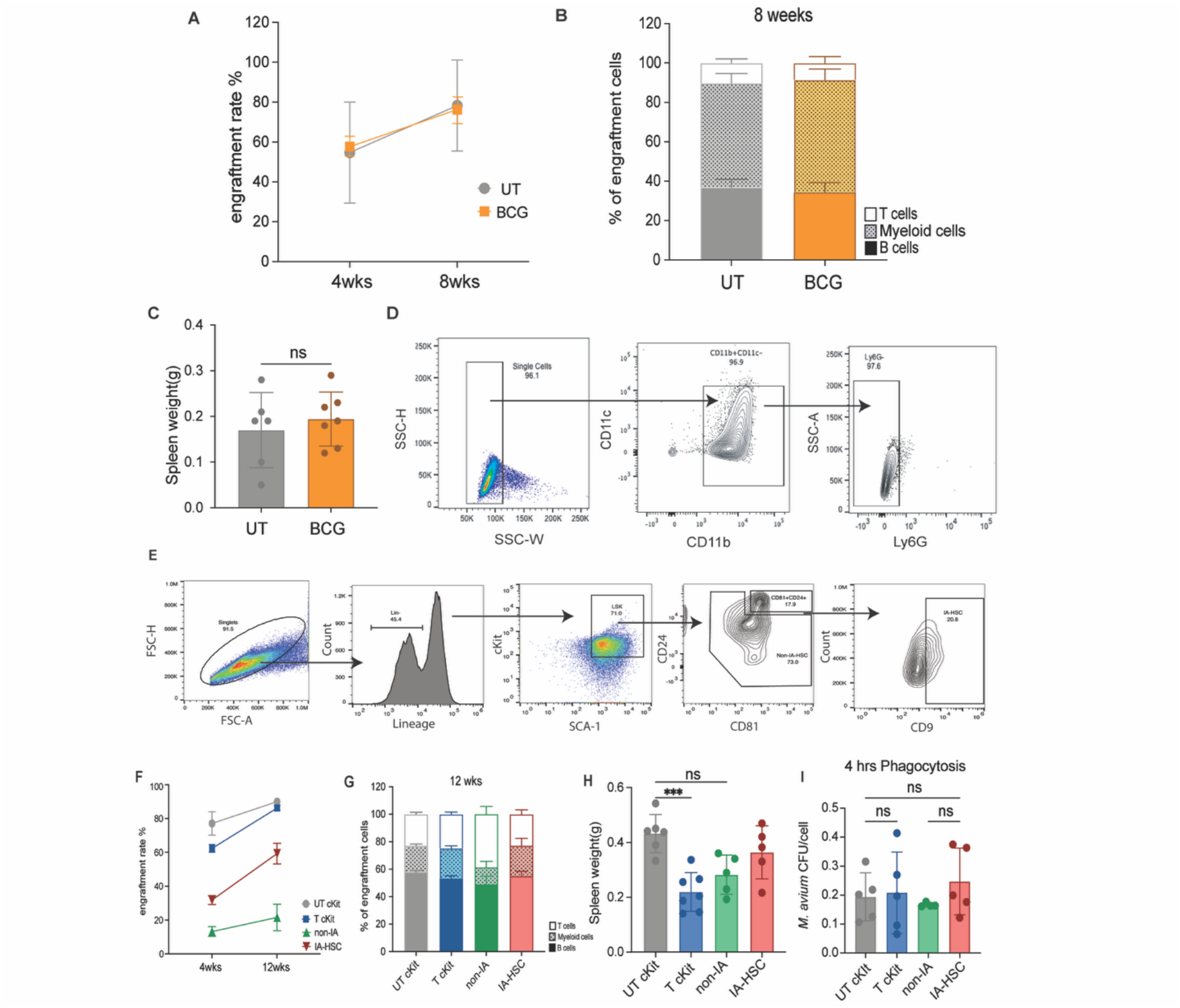
Functional assessment of trained IA-HSC-derived hematopoiesis and macrophage responses following transplantation. (A) Engraftment of donor-derived CD45.1 cells in *Rag1^-/-^* recipients transplanted with 2×10^5^ CD45.1 Lin-cKit+ HSPCs together with 2×10^5^ CD45.2 rescue bone marrow (n=4-6). (B) Donor-derived myeloid, lymphoid, and B Cell lineage distribution in recipients of untrained or BCG-trained Lin^-^cKit^+^ HSPCs. (n=4-6). (C) Spleen weights at 10 weeks post-transplant followed by 4 weeks *M. avium* infection (n=4-6). (D) Representative gating strategies of bone marrow-derived macrophages (BMDMs). Doublets were excluded, and macrophages were defined as CD11b^+^CD11c^-^ Ly6G^-^ cells. (E) Representative flow cytometry gating strategy for IA-HSCs (Lin-Sca+cKit+CD81+CD24a+CD9+) and non-IA-HSCs (Lin-Sca+cKit+ cells excluding IA-HSCs) (F) Engraftment of donor-derived CD45.2 cells following transplantation of untrained cKit+ HSPCs, or *M. avium*-trained cKit+ HSPCs, IA-HSCs, or trained HSPCs, excluding IA-HSCs(non-IA-HSCs) with rescue bone marrow (n=5-7). (G) Donor—derived lineage distribution in recipients described in (E). (H) Spleen weights at 12 weeks post-transplant followed by 4 weeks of *M. avium* infection (n=5-7). (I) CFUs from donor-derived BMDMs at 4 hours post-infection (n=4-6 technical replicates). Data are representative of two independent experiments. Mean ± SD. Statistics: unpaired two-tailed t test with Welch’s correction (A, C); one-way ANOVA with Tukey’s multiple comparisons (E–H). ns=nonsignificant; ***P < 0.001.

**Figure S2. Related to Figure 2.**
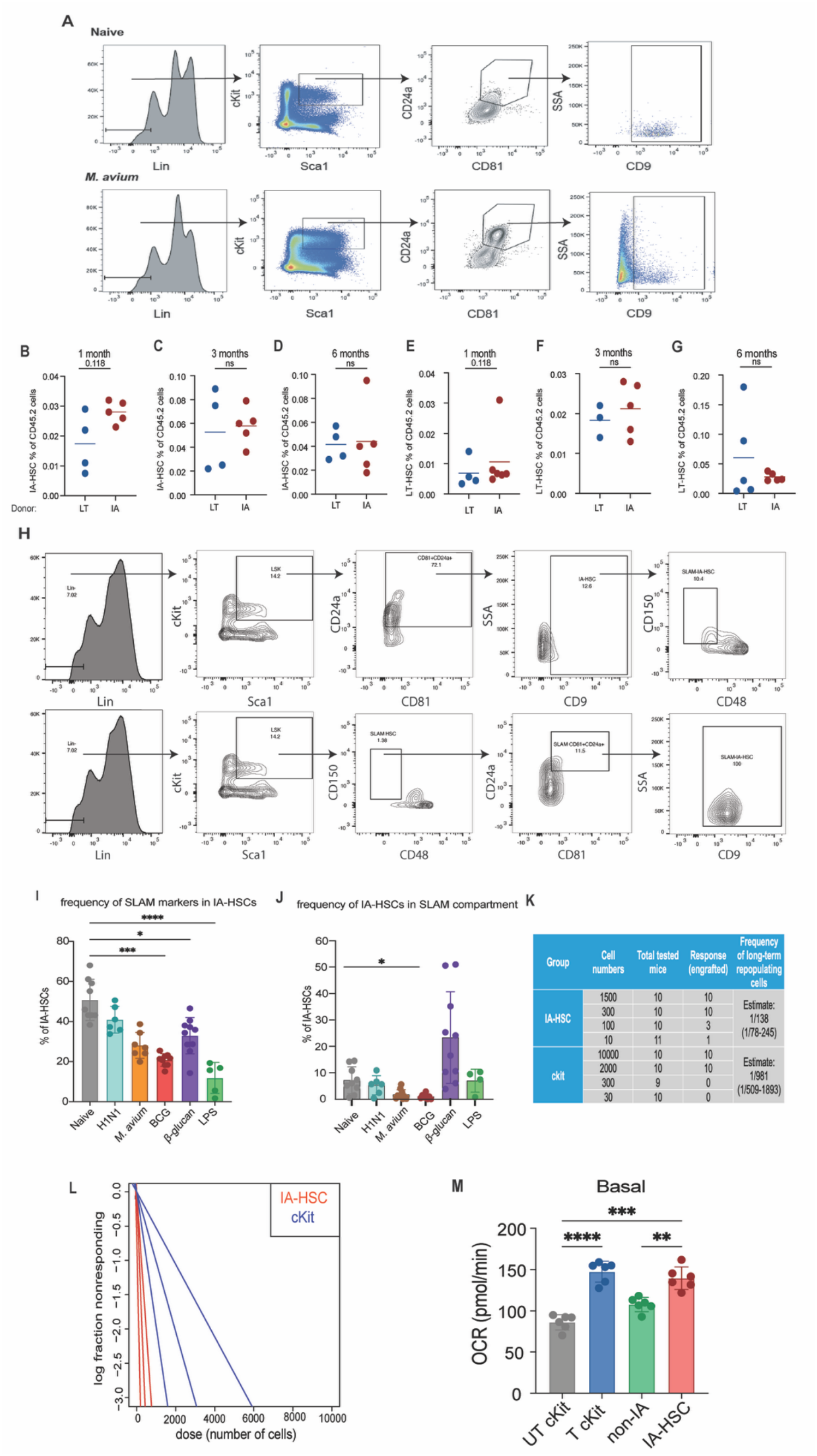
Transplantation of IA-HSCs does not alter donor-derived IA-HSC frequency and further validates IA-HSC phenotypic and functional properties. (A) Representative flow-cytometry gating strategy for IA-HSCs in Naïve and *M. avium* infected mice (Lin^-^Sca^+^cKit^+^CD81^+^CD24a^+^CD9^+^). (B-D) Frequency of IA-HSCs within donor-derived CD45.2 cells at 1, 3, and 6 months following transplantation of 3,000 CD45.2 IA-HSCs or 250 untrained LT-HSCs together with 2 × 10⁵ CD45.1 rescue bone marrow (n = 4–7). (E-G) Frequency of LT-HSCs within donor-derived CD45.2 cells at the indicated time points in the same recipients. (H) Representative flow-cytometry gating strategies for SLAM-IA-HSCs (Lin^-^ Sca^+^cKit^+^CD81^+^CD24a^+^CD9^+^CD150^+^CD48^-^). (I) The frequency of SLAM-HSCs within IA-HSCs upon challenge with different inflammatory training agents (n=5-10). (J) The frequency of IA-HSCs within SLAM-HSCs upon challenge with different inflammatory training agents (n=5-10). (K) Summary of transplant groups and injecting cell numbers in the extreme limiting dilution assay (ELDA) experiment. (L) Frequency of long-term repopulating cells within IA-HSCs vs cKit^+^ HSPCs (n=9-11). (M) Basal respiration of BMDMs derived from naive vs *M. avium* trained HSPCs, IA-HSCs, or non-IA-HSCs (n=6). (A-F) are representative of one experiment. G-J data are representative of two independent experiments. Mean ± SD. Statistics: unpaired two-tailed t test with Welch’s correction (A–F); one-way ANOVA with Tukey’s multiple comparisons (J). ns=nonsignificant; **P < 0.01; ***P < 0.001; ****P < 0.0001.

**Figure S3. Related to Figure 3.**
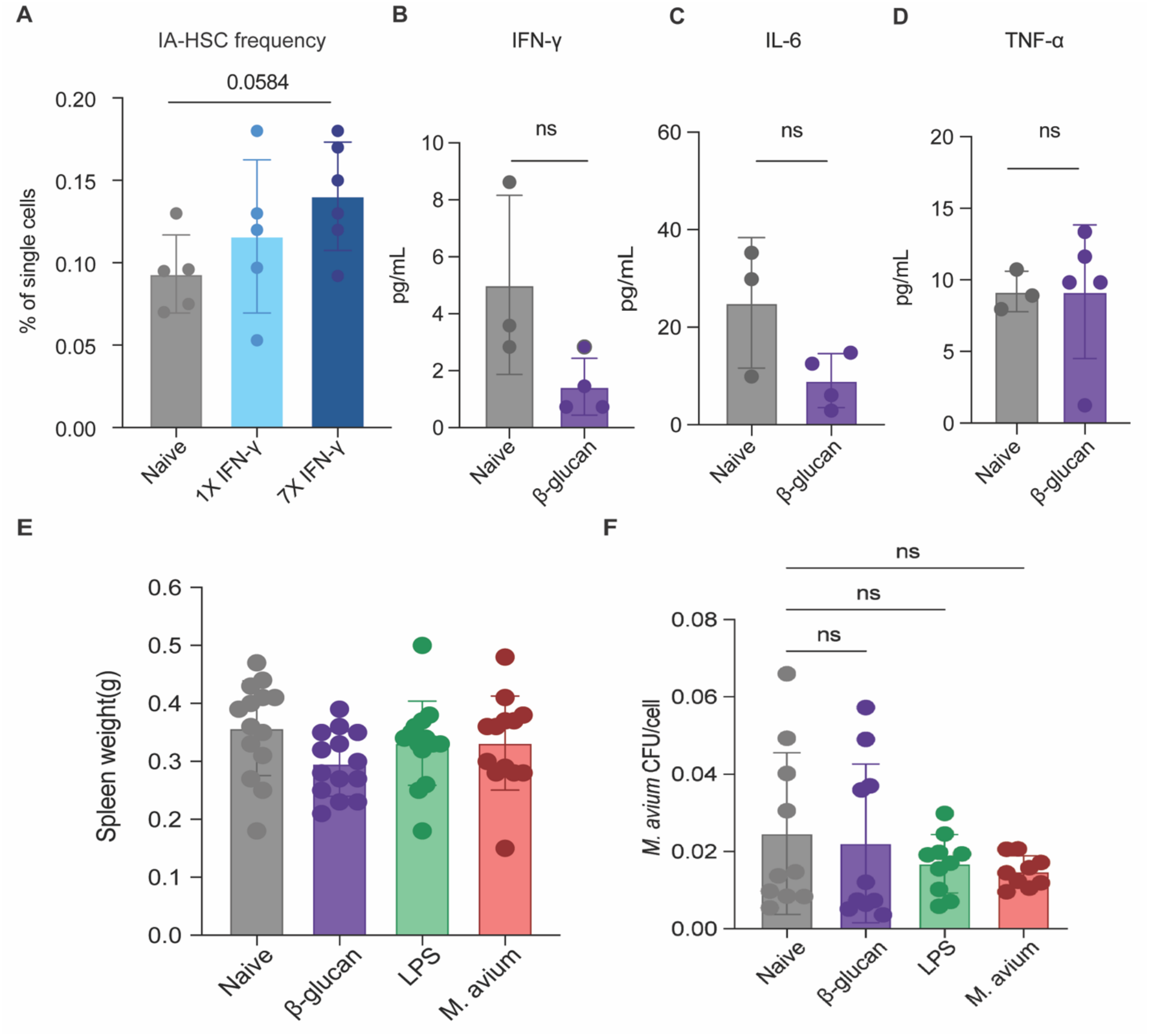
IA-HSC responses to inflammatory training and functional outcomes after transplantation. (A) Frequency of IA-HSCs in the bone marrow following repeated IFN-γ administration (1X or 7X IFN-γ) (n=5-6). (B) IFN-γ production in mouse serum 1 month after β-glucan stimulation (n=3-5). (C) IL-6 production in mouse serum 1 month after β-glucan stimulation (n=3-5). (D) TNF-α production in mouse serum 1 month after β-glucan stimulation (n=3-5) (E) Spleen weights of recipients at 12 weeks post-transplant, followed by 4 weeks of *M. avium* infection (n=6-8). (F) CFU counts from donor-derived BMDMs at 4 hours post-infection. (n=4-6 technical replicates). (E) is representative of two independent experiments; (B) and (C) show pooled data from two independent experiments. Mean ± SD. Statistics were determined using one-way ANOVA with Tukey’s multiple comparisons (A-D), unpaired two-tailed t test with Welch’s correction (E-G). ns=nonsignificant; *P < 0.05; ***P < 0.001; ****P < 0.0001.

**Figure S4. Related to Figure 4.**
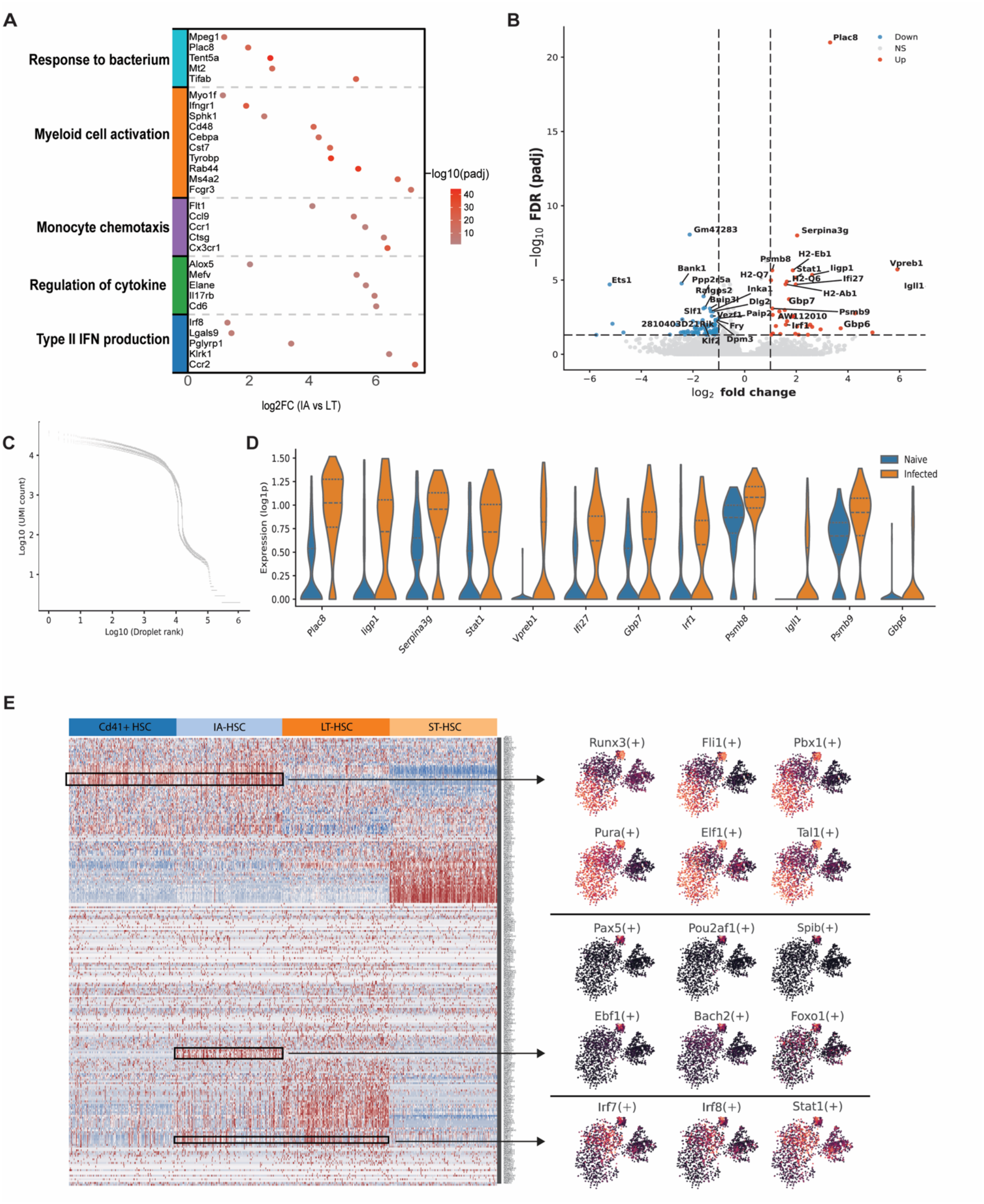
Transcriptomic signatures and regulatory programs of IA-HSCs following *M. avium* infection. (A) Over-representation analysis (ORA) gene ontology pathways enriched in bulk-RNAseq of IA-HSCs vs. LT-HSCs. (B) Differentially expressed genes (DEG) by scRNAseq of *M. avium*-infected vs naïve IA-HSCs highlighting interferon effectors (*Irf1, Stat1*), innate defense (*Gbp6, Gbp7*), *Plac8*, antigen presentation genes, and *Psmb8*. Padjust<0.1; |log2FC>1|, by t-test. (C) A knee plot illustrating quality control metrics used for scRNA-seq. (D) Raincloud plots showing representative upregulated genes in *M. avium*-infected IA-HSCs by scRNAseq. (E) Regulon specificity analysis of scRNA-seq data, identifying IA-HSC-specific transcription factor regulons.

**Figure S5. Related to Figure 5.**
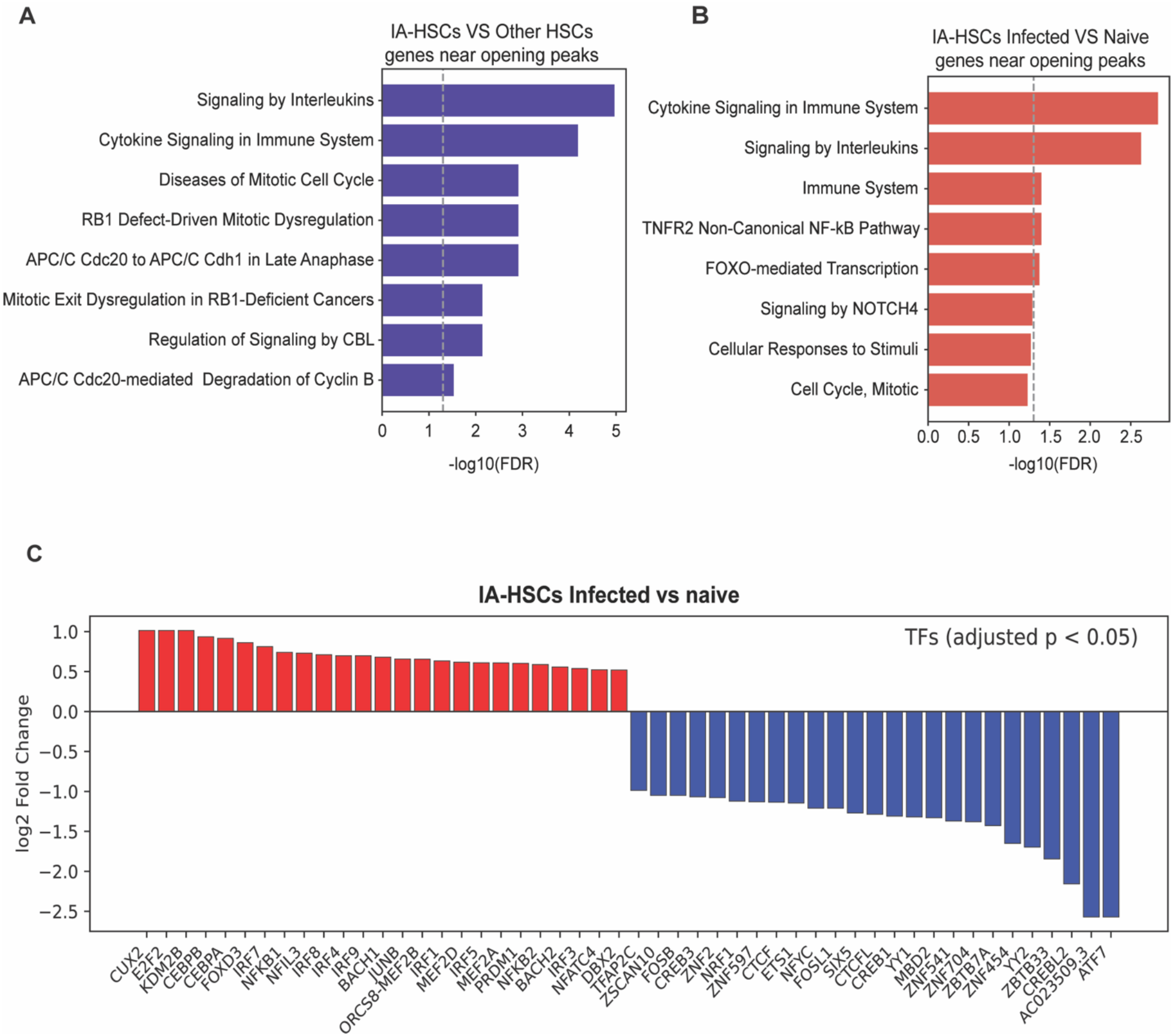
Chromatin Accessibility, transcription factor motif analysis of IA-HSCs. (A) GO pathway enrichment of genes linked to accessible chromatin regions in IA-HSCs versus other HSCs. (B) GO pathway enrichment of genes linked to accessible chromatin regions in infected versus naive IA-HSCs. (C) motif enrichment analysis in infected versus naive IA-HSCs. scATAC-seq TF motif enrichment of IA-HSCs versus all other HSC subsets, independent of infection status, identifies IA-HSC-specific regulatory factors and accessible chromatin regions distinguishing IA-HSCs.

**Figure S6. Related to Figure 6.**
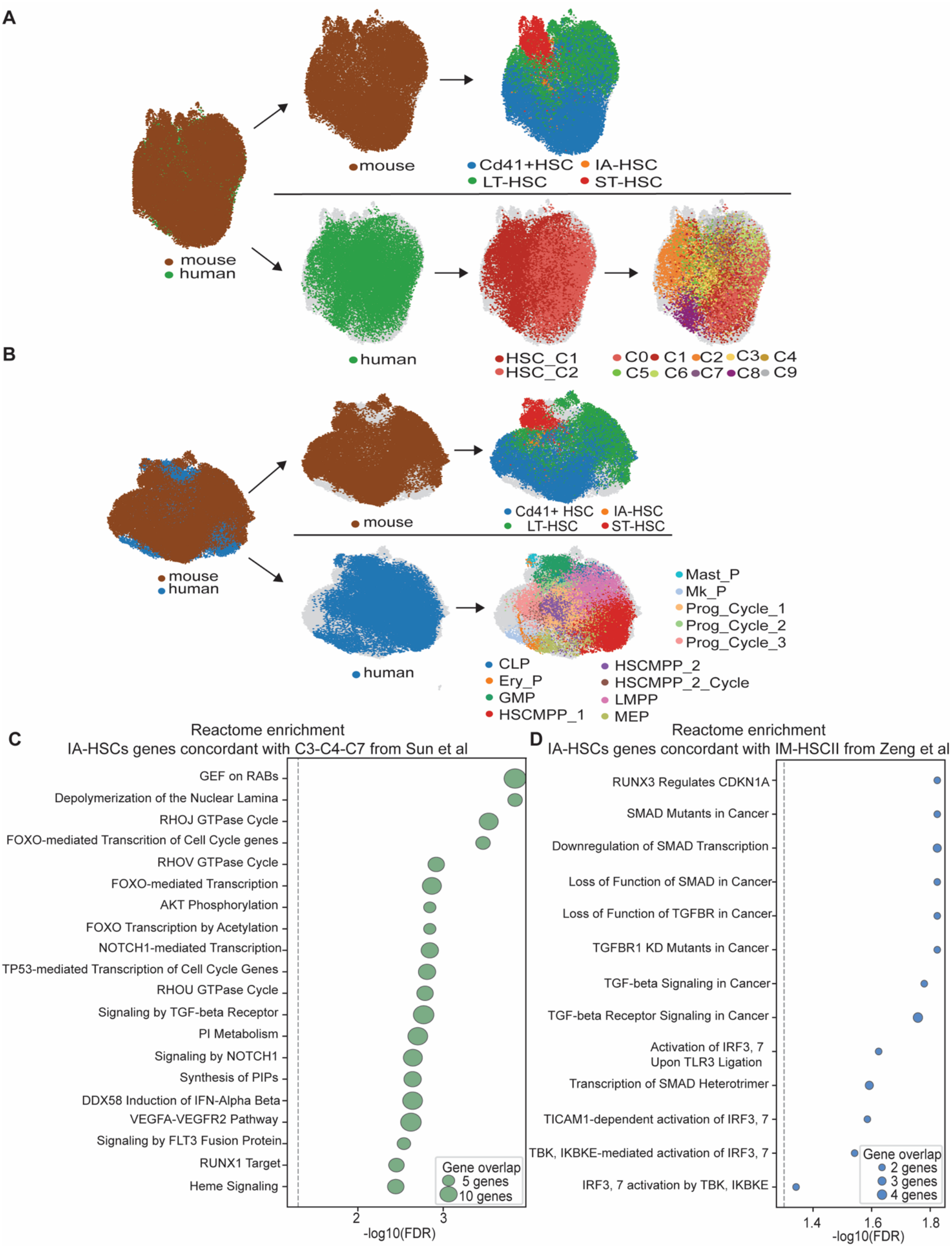
Cross-species embedding of IA-HSCs. (A) Cross-species integration of the IA-HSC dataset with a human BCG-vaccinated dataset. Species and HSC subclass annotations are shown. Conserved neighborhood structures and shared IA-HSC-like populations are observed across datasets. (B) Similarly to (B), cross-species integration of the IA-HSC dataset with a published human TNF-α/LPS-stimulated dataset. (C) Reactome pathway enrichment of genes concordant between IA-HSCs and human C3/C4/C7 HSC clusters by the per-gene correlation with the cross-species integration axis. Enrichment is shown for Reactome terms with fewer than 100 annotated genes and FDR < 0.05 (top 20 terms by FDR). Dot size represents gene count. (D) Similarly to (C), Reactome pathway enrichment of genes concordant between IA-HSCs and human IM-HSCII cells.

**Supplementary Table 1.** scRNA-seq and scATAC-seq sorted populations.

| Hematopoietic cell type | Cellular fraction | Cell markers |
|---|---|---|
| LT-HSCs | Kit<sup>+</sup> | Lin<sup>-</sup>cKit<sup>+</sup>CD150<sup>+</sup>CD48<sup>-</sup>Flk2<sup>-</sup>CD34<sup>-</sup> |
| MPP3 | cKit<sup>+</sup> | Lin<sup>-</sup>cKit<sup>+</sup>CD150<sup>-</sup>CD48<sup>+</sup>Flk2<sup>-</sup>CD34<sup>+</sup> |
| GMP | cKit<sup>+</sup> | Lin<sup>-</sup>cKit<sup>+</sup>CD41<sup>-</sup>CD16/CD32<sup>+</sup> |
| CD41<sup>+</sup>HSCs | cKit<sup>+</sup> | Lin<sup>-</sup>cKit<sup>+</sup>CD150<sup>+</sup>CD48<sup>-</sup>CD41<sup>+</sup>(Geka and Graf Blood 2013) |
| Inflammatory macrophages | cKit<sup>-</sup> | B220<sup>-</sup>Gr1<sup>+</sup>Mac-1<sup>+</sup>CD3<sup>-</sup>CD11c<sup>-</sup>Ly6g<sup>-</sup>Ly6c<sup>+</sup> |
| Neutrophils | cKit<sup>-</sup> | B220<sup>-</sup>Gr1<sup>+</sup>Mac-1<sup>+</sup>CD3<sup>-</sup>CD11c<sup>-</sup>Ly6g<sup>+</sup> |
| B cells | cKit<sup>-</sup> | B220<sup>+</sup>Gr1<sup>-</sup>Mac-1<sup>-</sup>CD3<sup>-</sup> |

## References

1. I. Mitroulis, K. Ruppova, B. Wang, L.-S. Chen, M. Grzybek, T. Grinenko, A. Eugster, M. Troullinaki, A. Palladini, I. Kourtzelis, A. Chatzigeorgiou, A. Schlitzer, M. Beyer, L. A. B. Joosten, B. Isermann, M. Lesche, A. Petzold, K. Simons, I. Henry, A. Dahl, J. L. Schultze, B. Wielockx, N. Zamboni, P. Mirtschink, Ü. Coskun, G. Hajishengallis, M. G. Netea, T. Chavakis, Modulation of Myelopoiesis Progenitors Is an Integral Component of Trained Immunity. Cell 172, 147–161.e12 (2018).

2. M. G. Netea, J. Domínguez-Andrés, L. B. Barreiro, T. Chavakis, M. Divangahi, E. Fuchs, L. A. B. Joosten, J. W. M. van der Meer, M. M. Mhlanga, W. J. M. Mulder, N. P. Riksen, A. Schlitzer, J. L. Schultze, C. Stabell Benn, J. C. Sun, R. J. Xavier, E. Latz, Defining trained immunity and its role in health and disease. Nat Rev Immunol 20, 375–388 (2020).

3. E. Kaufmann, J. Sanz, J. L. Dunn, N. Khan, L. E. Mendonça, A. Pacis, F. Tzelepis, E. Pernet, A. Dumaine, J.-C. Grenier, F. Mailhot-Léonard, E. Ahmed, J. Belle, R. Besla, B. Mazer, I. L. King, A. Nijnik, C. S. Robbins, L. B. Barreiro, M. Divangahi, BCG Educates Hematopoietic Stem Cells to Generate Protective Innate Immunity against Tuberculosis. Cell 172, 176–190.e19 (2018).

4. S.-C. Cheng, J. Quintin, R. A. Cramer, K. M. Shepardson, S. Saeed, V. Kumar, E. J. Giamarellos-Bourboulis, J. H. A. Martens, N. A. Rao, A. Aghajanirefah, G. R. Manjeri, Y. Li, D. C. Ifrim, R. J. W. Arts, B. M. J. W. van der Veer, P. M. T. Deen, C. Logie, L. A. O’Neill, P. Willems, F. L. van de Veerdonk, J. W. M. van der Meer, A. Ng, L. A. B. Joosten, C. Wijmenga, H. G. Stunnenberg, R. J. Xavier, M. G. Netea, mTOR- and HIF-1α–mediated aerobic glycolysis as metabolic basis for trained immunity. Science 345, 1250684 (2014).

5. R. J. W. Arts, A. Carvalho, C. La Rocca, C. Palma, F. Rodrigues, R. Silvestre, J. Kleinnijenhuis, E. Lachmandas, L. G. Gonçalves, A. Belinha, C. Cunha, M. Oosting, L. A. B. Joosten, G. Matarese, R. Van Crevel, M. G. Netea, Immunometabolic Pathways in BCG-Induced Trained Immunity. Cell Reports 17, 2562–2571 (2016).

6. B. de Laval, J. Maurizio, P. K. Kandalla, G. Brisou, L. Simonnet, C. Huber, G. Gimenez, O. Matcovitch-Natan, S. Reinhardt, E. David, A. Mildner, A. Leutz, B. Nadel, C. Bordi, I. Amit, S. Sarrazin, M. H. Sieweke, C/EBPβ-Dependent Epigenetic Memory Induces Trained Immunity in Hematopoietic Stem Cells. Cell Stem Cell 26, 657–674.e8 (2020).

7. B. N. Kain, B. T. Tran, P. N. Luna, R. Cao, D. T. Le, M. A. Florez, L. Maneix, J. D. Toups, D. E. Morales-Mantilla, S. Koh, H. Han, R. Jaksik, Y. Huang, A. Catic, C. A. Shaw, K. Y. King, Hematopoietic stem and progenitor cells confer cross-protective trained immunity in mouse models. iScience 26, 107596 (2023).

8. J.-G. Cheong, A. Ravishankar, S. Sharma, C. N. Parkhurst, S. A. Grassmann, C. K. Wingert, P. Laurent, S. Ma, L. Paddock, I. C. Miranda, E. O. Karakaslar, D. Nehar-Belaid, A. Thibodeau, M. J. Bale, V. K. Kartha, J. K. Yee, M. Y. Mays, C. Jiang, A. W. Daman, A. Martinez de Paz, D. Ahimovic, V. Ramos, A. Lercher, E. Nielsen, S. Alvarez-Mulett, L. Zheng, A. Earl, A. Yallowitz, L. Robbins, E. LaFond, K. L. Weidman, S. Racine-Brzostek, H. S. Yang, D. R. Price, L. Leyre, A. F. Rendeiro, H. Ravichandran, J. Kim, A. C. Borczuk, C. M. Rice, R. B. Jones, E. J. Schenck, R. J. Kaner, A. Chadburn, Z. Zhao, V. Pascual, O. Elemento, R. E. Schwartz, J. D. Buenrostro, R. E. Niec, F. J. Barrat, L. Lief, J. C. Sun, D. Ucar, S. Z. Josefowicz, Epigenetic memory of coronavirus infection in innate immune cells and their progenitors. Cell 186, 3882–3902.e24 (2023).

9. I. Mitroulis, K. Ruppova, B. Wang, L.-S. Chen, M. Grzybek, T. Grinenko, A. Eugster, M. Troullinaki, A. Palladini, I. Kourtzelis, A. Chatzigeorgiou, A. Schlitzer, M. Beyer, L. A. B. Joosten, B. Isermann, M. Lesche, A. Petzold, K. Simons, I. Henry, A. Dahl, J. L. Schultze, B. Wielockx, N. Zamboni, P. Mirtschink, Ü. Coskun, G. Hajishengallis, M. G. Netea, T. Chavakis, Modulation of Myelopoiesis Progenitors Is an Integral Component of Trained Immunity. Cell 172, 147–161.e12 (2018).

10. B. T. Tran, P. N. Luna, R. Cao, D. T. Le, A. Thatavarty, L. Maneix, B. N. Kain, S. Koh, A. Catic, K. Y. King, Rare epigenetic alterations are conserved across hematopoietic differentiation stages after mycobacterial infection. JCI Insight 11 (2026).

11. T. S. Mills, B. Kain, M. A. Burchill, E. Danis, E. D. Lucas, R. Culp-Hill, C. M. Cowan, W. E. Schleicher, S. B. Patel, B. T. Tran, R. Cao, A. Goodspeed, S. Ferrara, S. Bevers, B. A. Jirón Tamburini, J. R. Roede, A. D’Alessandro, K. Y. King, E. M. Pietras, A distinct metabolic and epigenetic state drives trained immunity in HSC-derived macrophages from autoimmune mice. Cell Stem Cell 31, 1630–1649.e8 (2024).

12. S. Bekkering, R. J. W. Arts, B. Novakovic, I. Kourtzelis, C. D. C. C. Van Der Heijden, Y. Li, C. D. Popa, R. Ter Horst, J. Van Tuijl, R. T. Netea-Maier, F. L. Van De Veerdonk, T. Chavakis, L. A. B. Joosten, J. W. M. Van Der Meer, H. Stunnenberg, N. P. Riksen, M. G. Netea, Metabolic Induction of Trained Immunity through the Mevalonate Pathway. Cell 172, 135–146.e9 (2018).

13. V. D. Balise, C. A. Saito-Reis, J. M. Gillette, Tetraspanin Scaffold Proteins Function as Key Regulators of Hematopoietic Stem Cells. Front Cell Dev Biol 8, 598 (2020).

14. H. Nakasone, M. Kikuchi, K. Kawamura, Y. Akahoshi, M. Sato, S. Kawamura, N. Yoshino, J. Takeshita, K. Yoshimura, Y. Misaki, A. Gomyo, A. Tanihara, M. Kusuda, M. Tamaki, S.-I. Kimura, S. Kako, Y. Kanda, Increased CD83 expression of CD34-positive monocytes in donors during peripheral blood stem cell mobilization in humans. Sci Rep 9, 16499 (2019).

15. M. Quarmyne, P. L. Doan, H. A. Himburg, X. Yan, M. Nakamura, L. Zhao, N. J. Chao, J. P. Chute, Protein tyrosine phosphatase-σ regulates hematopoietic stem cell-repopulating capacity. J Clin Invest 125, 177–182 (2015).

16. F. F. K. Mensah, C. W. Armstrong, V. Reddy, A. S. Bansal, S. Berkovitz, M. J. Leandro, G. Cambridge, CD24 Expression and B Cell Maturation Shows a Novel Link With Energy Metabolism: Potential Implications for Patients With Myalgic Encephalomyelitis/Chronic Fatigue Syndrome. Front Immunol 9, 2421 (2018).

17. C. Brosseau, L. Colas, A. Magnan, S. Brouard, CD9 Tetraspanin: A New Pathway for the Regulation of Inflammation? Front Immunol 9, 2316 (2018).

18. K. K. Lin, L. Rossi, N. C. Boles, B. E. Hall, T. C. George, M. A. Goodell, CD81 is essential for the re-entry of hematopoietic stem cells to quiescence following stress-induced proliferation via deactivation of the Akt pathway. PLoS Biol 9, e1001148 (2011).

19. J. Quintin, S. Saeed, J. H. A. Martens, E. J. Giamarellos-Bourboulis, D. C. Ifrim, C. Logie, L. Jacobs, T. Jansen, B.-J. Kullberg, C. Wijmenga, L. A. B. Joosten, R. J. Xavier, J. W. M. van der Meer, H. G. Stunnenberg, M. G. Netea, Candida albicans infection affords protection against reinfection via functional reprogramming of monocytes. Cell Host Microbe 12, 223–232 (2012).

20. Y. Hu, G. K. Smyth, ELDA: extreme limiting dilution analysis for comparing depleted and enriched populations in stem cell and other assays. J Immunol Methods 347, 70–78 (2009).

21. Y. Sohrabi, S. M. M. Lagache, L. Schnack, R. Godfrey, F. Kahles, D. Bruemmer, J. Waltenberger, H. M. Findeisen, mTOR-Dependent Oxidative Stress Regulates oxLDL-Induced Trained Innate Immunity in Human Monocytes. Front Immunol 9, 3155 (2018).

22. L. D. Osellame, T. S. Blacker, M. R. Duchen, Cellular and molecular mechanisms of mitochondrial function. Best Practice & Research Clinical Endocrinology & Metabolism 26, 711–723 (2012).

23. M.-D. Filippi, The multifaceted role of mitochondria in HSC fate decisions: energy and beyond. Experimental Hematology 128, 19–29 (2023).

24. J. J. Mistry, C. R. Marlein, J. A. Moore, C. Hellmich, E. E. Wojtowicz, J. G. W. Smith, I. Macaulay, Y. Sun, A. Morfakis, A. Patterson, R. H. Horton, D. Divekar, C. J. Morris, A. Haestier, F. Di Palma, N. Beraza, K. M. Bowles, S. A. Rushworth, ROS-mediated PI3K activation drives mitochondrial transfer from stromal cells to hematopoietic stem cells in response to infection. Proc Natl Acad Sci U S A 116, 24610–24619 (2019).

25. S. J. C. F. M. Moorlag, N. Khan, B. Novakovic, E. Kaufmann, T. Jansen, R. van Crevel, M. Divangahi, M. G. Netea, β-Glucan Induces Protective Trained Immunity against Mycobacterium tuberculosis Infection: A Key Role for IL-1. Cell Rep 31, 107634 (2020).

26. A. Kang, G. Ye, S. Afkhami, F. Aleithan, K. Singh, A. Dvorkin-Gheva, T. Berg, M. S. Miller, M. Jeyanathan, Z. Xing, LPS-induced lung tissue-resident trained innate immunity provides differential protection against pneumococci and SARS-CoV-2. Cell Reports 43 (2024).

27. S. Zahalka, P. Starkl, M. L. Watzenboeck, A. Farhat, M. Radhouani, F. Deckert, A. Hladik, K. Lakovits, F. Oberndorfer, C. Lassnig, B. Strobl, K. Klavins, M. Matsushita, D. E. Sanin, K. M. Grzes, E. J. Pearce, A.-D. Gorki, S. Knapp, Trained immunity of alveolar macrophages requires metabolic rewiring and type 1 interferon signaling. Mucosal Immunol 15, 896–907 (2022).

28. K. C. Higa, A. Goodspeed, J. S. Chavez, M. De Dominici, E. Danis, V. Zaberezhnyy, J. L. Rabe, D. G. Tenen, E. M. Pietras, J. DeGregori, Chronic interleukin-1 exposure triggers selection for Cebpa-knockout multipotent hematopoietic progenitors. J Exp Med 218, e20200560 (2021).

29. T. Zhang, J. Fu, G. Chen, X. Zhang, Plac8-ERK pathway modulation of monocyte function in sepsis. Cell Death Discov. 10, 308 (2024).

30. H.-X. Su, L.-L. Xu, P.-B. Li, H.-L. Bi, W.-X. Jiang, H.-H. Li, Psmb8 inhibits mitochondrial fission and alleviates myocardial ischaemia/reperfusion injury by targeting Drp1 degradation. Cell Death Dis 15, 803 (2024).

31. W.-N. Jin, F.-D. Shi, Proteasome 20S beta 8 (PSMB8) as a metabolic switcher of neuronal ferroptosis in multiple sclerosis. Cell Death Differ, 1–3 (2025).

32. H. Wang, H. C. Morse, IRF8 regulates myeloid and B lymphoid lineage diversification. Immunol Res 43, 109–117 (2009).

33. D. Li, Y. Zhang, Q. Qiu, J. Wang, X. Zhao, B. Jiao, X. Zhang, S. Yu, P. Xu, Y. Dan, X. Xiao, P. Wang, M. Liu, Z. Xia, Z. Huang, R. Zhang, J. Li, X. Xie, Y. Zhang, C. Liu, P. Liu, R. Ren, IRF8 Impacts Self-Renewal of Hematopoietic Stem Cells by Regulating TLR9 Signaling Pathway of Innate Immune Cells. Adv Sci (Weinh) 8, e2101031 (2021).

34. M. A. Florez, K. A. Matatall, Y. Jeong, L. Ortinau, P. W. Shafer, A. M. Lynch, R. Jaksik, M. Kimmel, D. Park, K. Y. King, Interferon Gamma Mediates Hematopoietic Stem Cell Activation and Niche Relocalization through BST2. Cell Reports 33, 108530 (2020).

35. M. A. Florez, A. Thatavarty, D. T. Le, H. A. Hill, Y. Jeong, B. M. Ho, P. Kus, T. K. Wathan, B. N. Kain, S. Huang, D. Park, K. Y. King, BST2 facilitates activation of hematopoietic stem cells through ERK signaling. Exp Hematol 140, 104653 (2024).

36. S. J. Sun, R. Aguirre-Gamboa, L. C. J. de Bree, J. Sanz, A. Dumaine, W. J. F. M. van der Velden, L. A. B. Joosten, S. Khader, M. Divangahi, M. G. Netea, L. B. Barreiro, BCG vaccination alters the epigenetic landscape of progenitor cells in human bone marrow to influence innate immune responses. Immunity 57, 2095–2107.e8 (2024).

37. B. T. Tran, V. Jeyanathan, R. Cao, E. Kaufmann, K. Y. King, Hematopoietic stem and progenitor cells as a reservoir for trained immunity. Elife 14, e106610 (2025).

38. A. G. X. Zeng, M. S. Nagree, N. A. Jakobsen, S. Shah, A. Varesi, J. R. W. Kang, A. Murison, J.-G. Cheong, S. Turkalj, X. Zhang, F. A. Radtke, T.-A. Abera, I. N. X. Lim, L. Jin, J. Araújo, A. G. Aguilar-Navarro, D. Parris, J. McLeod, H. Kim, H. S. Lee, L. Zhang, M. Boulanger, E. Bader, E. Gbeha, C. N. Parkhurst, E. Wagenblast, E. Flores-Figueroa, B. Wang, G. W. Schwartz, L. D. Shultz, A. S. Nam, H. L. Grimes, S. Z. Josefowicz, P. Awadalla, P. Vyas, J. E. Dick, S. Z. Xie, Human haematopoietic stem cells remember inflammatory stress. Nature 655, 458–467 (2026).

39. H. Cheng, Z. Zheng, T. Cheng, New paradigms on hematopoietic stem cell differentiation. Protein Cell 11, 34–44 (2020).

40. X.-Y. Zhou, R. Gao, J. Hu, D.-P. Gao, Y.-L. Liao, J.-J. Yang, Trained Innate Immunity by Repeated Low-Dose Lipopolysaccharide Injections Displays Long-Term Neuroprotective Effects. Mediators Inflamm 2020, 8191079 (2020).

41. M. T. Baldridge, K. Y. King, N. C. Boles, D. C. Weksberg, M. A. Goodell, Quiescent haematopoietic stem cells are activated by IFN-gamma in response to chronic infection. Nature 465, 793–797 (2010).

42. R. Cao, A. Thatavarty, K. Y. King, Forged in the Fire: Lasting Impacts of Inflammation on Hematopoietic Progenitors. Exp Hematol 134, 104215 (2024).

43. Y. Wang, D. Gong, C. Yao, F. Zheng, T. Zhou, Q. Cao, X. Zhu, M. Wang, J. Zhu, Human monoclonal anti-TLR4 antibody negatively regulates lipopolysaccharide-induced inflammatory responses in mouse macrophages. Mol Med Rep 22, 4125–4134 (2020).

44. M. Turner, E. Schweighoffer, F. Colucci, J. P. D. Santo, V. L. Tybulewicz, Tyrosine kinase SYK: essential functions for immunoreceptor signalling. Immunology Today 21, 148–154 (2000).

45. Y. Zhao, C. Ju, K. Au, J. Zhu, B. Zhao, Y. Shang, X. Hu, Engagement of TLR and Dectin-1/Syk Signaling Is Required for Activation of Notch Targets in Dendritic Cells. Infectious Microbes & Diseases 3, 101 (2021).

46. M. Liu, F. Luo, C. Ding, S. Albeituni, X. Hu, Y. Ma, Y. Cai, L. McNally, M. A. Sanders, D. Jain, G. Kloecker, M. Bousamra, H. Zhang, R. M. Higashi, A. N. Lane, T. W.-M. Fan, J. Yan, Dectin-1 Activation by a Natural Product β-Glucan Converts Immunosuppressive Macrophages into an M1-like Phenotype. J Immunol 195, 5055–5065 (2015).

47. T. Wang, W. P. Lafuse, K. Takeda, S. Akira, B. S. Zwilling, Rapid Chromatin Remodeling of Toll-Like Receptor 2 Promoter During Infection of Macrophages with Mycobacterium avium1. J Immunol 169, 795–801 (2002).

48. C. G. Feng, C. A. Scanga, C. M. Collazo-Custodio, A. W. Cheever, S. Hieny, P. Caspar, A. Sher, Mice Lacking Myeloid Differentiation Factor 88 Display Profound Defects in Host Resistance and Immune Responses to Mycobacterium avium Infection Not Exhibited by Toll-Like Receptor 2 (TLR2)- and TLR4-Deficient Animals. J Immunol 171, 4758–4764 (2003).

49. M. Yadav, J. S. Schorey, The β-glucan receptor dectin-1 functions together with TLR2 to mediate macrophage activation by mycobacteria. Blood 108, 3168–3175 (2006).

50. W. An, S. Lakhina, J. Leong, K. Rawat, M. Husain, Host Innate Antiviral Response to Influenza A Virus Infection: From Viral Sensing to Antagonism and Escape. Pathogens 13 (2024).

51. A. Xagorari, K. Chlichlia, Toll-Like Receptors and Viruses: Induction of Innate Antiviral Immune Responses. Open Microbiol J 2, 49–59 (2008).

52. “RIG-I-like receptors: Molecular mechanism of activation and signaling” in Advances in Immunology (Academic Press, 2023; https://www.sciencedirect.com/science/chapter/bookseries/pii/S0065277623000020)vol. 158, pp. 1–74.

53. M. Yoneyama, H. Kato, T. Fujita, Physiological functions of RIG-I-like receptors. Immunity 57, 731–751 (2024).

54. J. Deguine, G. M. Barton, MyD88: a central player in innate immune signaling. F1000Prime Rep 6, 97 (2014).

55. N. Khan, J. Downey, J. Sanz, E. Kaufmann, B. Blankenhaus, A. Pacis, E. Pernet, E. Ahmed, S. Cardoso, A. Nijnik, B. Mazer, C. Sassetti, M. A. Behr, M. P. Soares, L. B. Barreiro, M. Divangahi, M. tuberculosis Reprograms Hematopoietic Stem Cells to Limit Myelopoiesis and Impair Trained Immunity. Cell 183, 752–770.e22 (2020).

56. U. K. Kar, L. A. B. Joosten, Training the trainable cells of the immune system and beyond. Nat Immunol 21, 115–119 (2020).

57. K. A. Matatall, M. Jeong, S. Chen, D. Sun, F. Chen, Q. Mo, M. Kimmel, K. Y. King, Chronic Infection Depletes Hematopoietic Stem Cells through Stress-Induced Terminal Differentiation. Cell Rep 17, 2584–2595 (2016).

58. D. Hormaechea-Agulla, K. A. Matatall, D. T. Le, B. Kain, X. Long, P. Kus, R. Jaksik, G. A. Challen, M. Kimmel, K. Y. King, Chronic infection drives Dnmt3a-loss-of-function clonal hematopoiesis via IFNγ signaling. Cell Stem Cell 28, 1428–1442.e6 (2021).

59. C. G. Feng, D. C. Weksberg, G. A. Taylor, A. Sher, M. A. Goodell, The p47 GTPase Lrg-47 (Irgm1) links host defense and hematopoietic stem cell proliferation. Cell Stem Cell 2, 83–89 (2008).

60. R. Rojony, M. Martin, A. Campeau, J. M. Wozniak, D. J. Gonzalez, P. Jaiswal, L. Danelishvili, L. E. Bermudez, Quantitative analysis of Mycobacterium avium subsp. hominissuis proteome in response to antibiotics and during exposure to different environmental conditions. Clin Proteomics 16, 39 (2019).

61. M. Bonora, K. Ito, C. Morganti, P. Pinton, K. Ito, Membrane-potential compensation reveals mitochondrial volume expansion during HSC commitment. Exp Hematol 68, 30–37.e1 (2018).

62. M. Bonora, C. Morganti, N. van Gastel, K. Ito, E. Calura, I. Zanolla, L. Ferroni, Y. Zhang, Y. Jung, G. Sales, P. Martini, T. Nakamura, F. M. Lasorsa, T. Finkel, C. P. Lin, B. Zavan, P. Pinton, I. Georgakoudi, C. Romualdi, D. T. Scadden, K. Ito, A mitochondrial NADPH-cholesterol axis regulates extracellular vesicle biogenesis to support hematopoietic stem cell fate. Cell Stem Cell 31, 359–377.e10 (2024).

63. J. Schindelin, I. Arganda-Carreras, E. Frise, V. Kaynig, M. Longair, T. Pietzsch, S. Preibisch, C. Rueden, S. Saalfeld, B. Schmid, J.-Y. Tinevez, D. J. White, V. Hartenstein, K. Eliceiri, P. Tomancak, A. Cardona, Fiji: an open-source platform for biological-image analysis. Nat Methods 9, 676–682 (2012).

64. D. Sage, L. Donati, F. Soulez, D. Fortun, G. Schmit, A. Seitz, R. Guiet, C. Vonesch, M. Unser, DeconvolutionLab2: An open-source software for deconvolution microscopy. Methods 115, 28–41 (2017).

65. P. A. Ewels, A. Peltzer, S. Fillinger, H. Patel, J. Alneberg, A. Wilm, M. U. Garcia, P. Di Tommaso, S. Nahnsen, The nf-core framework for community-curated bioinformatics pipelines. Nat Biotechnol 38, 276–278 (2020).

66. A. Dobin, C. A. Davis, F. Schlesinger, J. Drenkow, C. Zaleski, S. Jha, P. Batut, M. Chaisson, T. R. Gingeras, STAR: ultrafast universal RNA-seq aligner. Bioinformatics 29, 15–21 (2013).

67. R. Patro, G. Duggal, M. I. Love, R. A. Irizarry, C. Kingsford, Salmon provides fast and bias-aware quantification of transcript expression. Nat Methods 14, 417–419 (2017).

68. M. I. Love, W. Huber, S. Anders, Moderated estimation of fold change and dispersion for RNA-seq data with DESeq2. Genome Biol 15, 550 (2014).

69. T. Wu, E. Hu, S. Xu, M. Chen, P. Guo, Z. Dai, T. Feng, L. Zhou, W. Tang, L. Zhan, X. Fu, S. Liu, X. Bo, G. Yu, clusterProfiler 4.0: A universal enrichment tool for interpreting omics data. Innovation (Camb) 2, 100141 (2021).

70. G. X. Y. Zheng, J. M. Terry, P. Belgrader, P. Ryvkin, Z. W. Bent, R. Wilson, S. B. Ziraldo, T. D. Wheeler, G. P. McDermott, J. Zhu, M. T. Gregory, J. Shuga, L. Montesclaros, J. G. Underwood, D. A. Masquelier, S. Y. Nishimura, M. Schnall-Levin, P. W. Wyatt, C. M. Hindson, R. Bharadwaj, A. Wong, K. D. Ness, L. W. Beppu, H. J. Deeg, C. McFarland, K. R. Loeb, W. J. Valente, N. G. Ericson, E. A. Stevens, J. P. Radich, T. S. Mikkelsen, B. J. Hindson, J. H. Bielas, Massively parallel digital transcriptional profiling of single cells. Nat Commun 8, 14049 (2017).

71. A. T. L. Lun, S. Riesenfeld, T. Andrews, T. P. Dao, T. Gomes, participants in the 1st Human Cell Atlas Jamboree, J. C. Marioni, EmptyDrops: distinguishing cells from empty droplets in droplet-based single-cell RNA sequencing data. Genome Biol 20, 63 (2019).

72. S. L. Wolock, R. Lopez, A. M. Klein, Scrublet: Computational Identification of Cell Doublets in Single-Cell Transcriptomic Data. Cell Syst 8, 281–291.e9 (2019).

73. F. A. Wolf, P. Angerer, F. J. Theis, SCANPY: large-scale single-cell gene expression data analysis. Genome Biol 19, 15 (2018).

74. I. Virshup, S. Rybakov, F. J. Theis, P. Angerer, F. A. Wolf, anndata: Access and store annotated datamatrices. JOSS 9, 4371 (2024).

75. I. Korsunsky, N. Millard, J. Fan, K. Slowikowski, F. Zhang, K. Wei, Y. Baglaenko, M. Brenner, P. Loh, S. Raychaudhuri, Fast, sensitive and accurate integration of single-cell data with Harmony. Nat Methods 16, 1289–1296 (2019).

76. L. McInnes, J. Healy, J. Melville, UMAP: Uniform Manifold Approximation and Projection for Dimension Reduction. arXiv arXiv:1802.03426 [Preprint] (2020). 10.48550/arXiv.1802.03426.

77. V. A. Traag, L. Waltman, N. J. van Eck, From Louvain to Leiden: guaranteeing well-connected communities. Sci Rep 9, 5233 (2019).

78. E. Y. Chen, C. M. Tan, Y. Kou, Q. Duan, Z. Wang, G. V. Meirelles, N. R. Clark, A. Ma’ayan, Enrichr: interactive and collaborative HTML5 gene list enrichment analysis tool. BMC Bioinformatics 14, 128 (2013).

79. S. Hänzelmann, R. Castelo, J. Guinney, GSVA: gene set variation analysis for microarray and RNA-seq data. BMC Bioinformatics 14, 7 (2013).

80. S. Aibar, C. B. González-Blas, T. Moerman, V. A. Huynh-Thu, H. Imrichova, G. Hulselmans, F. Rambow, J.-C. Marine, P. Geurts, J. Aerts, J. van den Oord, Z. K. Atak, J. Wouters, S. Aerts, SCENIC: single-cell regulatory network inference and clustering. Nat Methods 14, 1083–1086 (2017).

81. G. La Manno, R. Soldatov, A. Zeisel, E. Braun, H. Hochgerner, V. Petukhov, K. Lidschreiber, M. E. Kastriti, P. Lönnerberg, A. Furlan, J. Fan, L. E. Borm, Z. Liu, D. van Bruggen, J. Guo, X. He, R. Barker, E. Sundström, G. Castelo-Branco, P. Cramer, I. Adameyko, S. Linnarsson, P. V. Kharchenko, RNA velocity of single cells. Nature 560, 494–498 (2018).

82. P. Weiler, M. Lange, M. Klein, D. Pe’er, F. Theis, CellRank 2: unified fate mapping in multiview single-cell data. Nat Methods 21, 1196–1205 (2024).

83. A. T. Satpathy, J. M. Granja, K. E. Yost, Y. Qi, F. Meschi, G. P. McDermott, B. N. Olsen, M. R. Mumbach, S. E. Pierce, M. R. Corces, P. Shah, J. C. Bell, D. Jhutty, C. M. Nemec, J. Wang, L. Wang, Y. Yin, P. G. Giresi, A. L. S. Chang, G. X. Y. Zheng, W. J. Greenleaf, H. Y. Chang, Massively parallel single-cell chromatin landscapes of human immune cell development and intratumoral T cell exhaustion. Nat Biotechnol 37, 925–936 (2019).

84. K. Zhang, N. R. Zemke, E. J. Armand, B. Ren, A fast, scalable and versatile tool for analysis of single-cell omics data. Nat Methods 21, 217–227 (2024).

85. C. Xu, R. Lopez, E. Mehlman, J. Regier, M. I. Jordan, N. Yosef, Probabilistic harmonization and annotation of single-cell transcriptomics data with deep generative models. Mol Syst Biol 17, e9620 (2021).

86. A. Gayoso, R. Lopez, G. Xing, P. Boyeau, V. Valiollah Pour Amiri, J. Hong, K. Wu, M. Jayasuriya, E. Mehlman, M. Langevin, Y. Liu, J. Samaran, G. Misrachi, A. Nazaret, O. Clivio, C. Xu, T. Ashuach, M. Gabitto, M. Lotfollahi, V. Svensson, E. da Veiga Beltrame, V. Kleshchevnikov, C. Talavera-López, L. Pachter, F. J. Theis, A. Streets, M. I. Jordan, J. Regier, N. Yosef, A Python library for probabilistic analysis of single-cell omics data. Nat Biotechnol 40, 163–166 (2022).

87. Y. Zhang, T. Liu, C. A. Meyer, J. Eeckhoute, D. S. Johnson, B. E. Bernstein, C. Nusbaum, R. M. Myers, M. Brown, W. Li, X. S. Liu, Model-based analysis of ChIP-Seq (MACS). Genome Biol 9, R137 (2008).

88. K. Hrovatin, A. A. Moinfar, L. Zappia, S. Parikh, A. T. Lapuerta, B. Lengerich, M. Kellis, F. J. Theis, Integrating single-cell RNA-seq datasets with substantial batch effects. BMC Genomics 26, 974 (2025).

