## Supplemental Materials for "Infection-activated hematopoietic stem cells harbor central trained immunity"

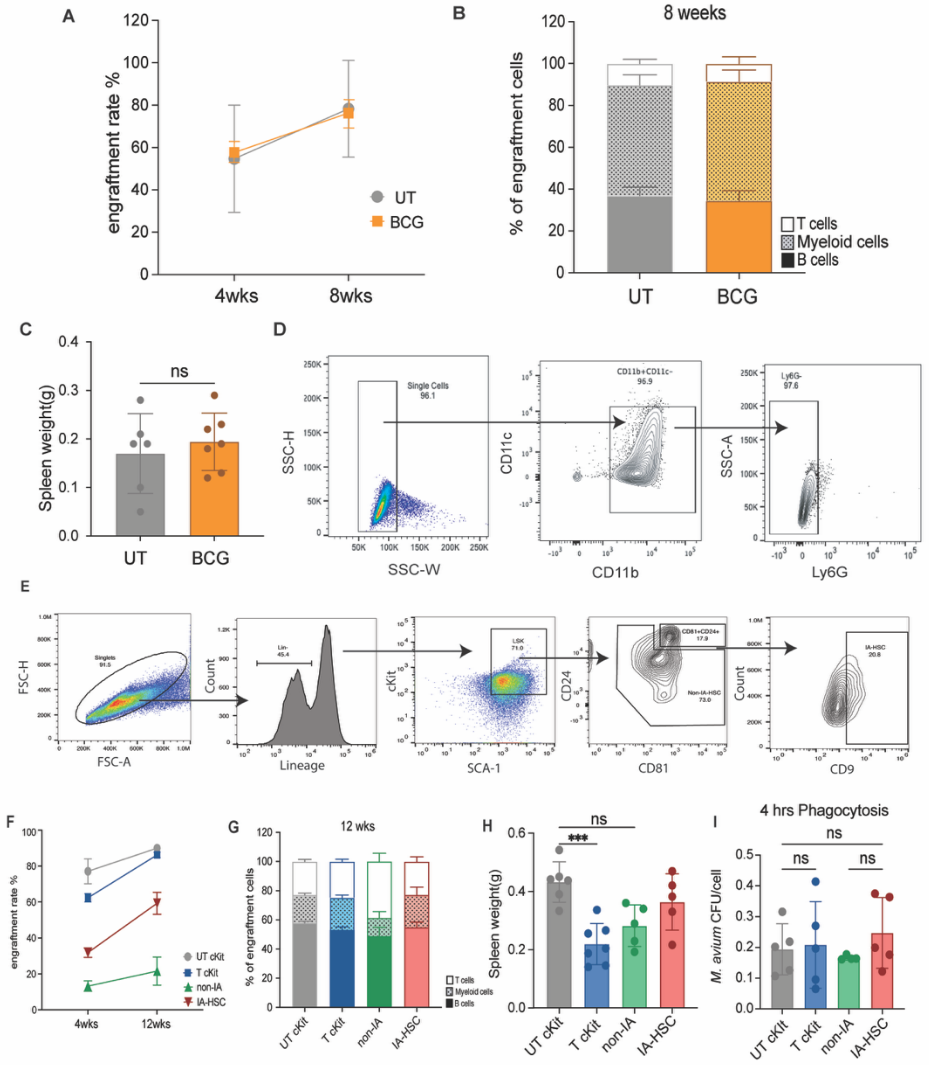



**Figure S1. Related to Figure 1. Functional assessment of trained IA-HSC-derived hematopoiesis and macrophage responses following transplantation.**

(A) Engraftment of donor-derived CD45.1 cells in *Rag1*$^{-/-}$ recipients transplanted with $2×10^5$ CD45.1 Lin-cKit+ HSPCs together with $2×10^5$ CD45.2 rescue bone marrow (n=4-6).

(B) Donor-derived myeloid, lymphoid, and B Cell lineage distribution in recipients of untrained or BCG-trained $Lin^-cKit^+$ HSPCs. (n=4-6).

(C) Spleen weights at 10 weeks post-transplant followed by 4 weeks *M. avium* infection (n=4-6).

(D) Representative gating strategies of bone marrow-derived macrophages (BMDMs). Doublets were excluded, and macrophages were defined as $CD11b^+CD11c^-$ $Ly6G^-$ cells.

(E) Representative flow cytometry gating strategy for IA-HSCs (Lin-Sca+cKit+CD81+CD24a+CD9+) and non-IA-HSCs (Lin-Sca+cKit+ cells excluding IA-HSCs)

(F) Engraftment of donor-derived CD45.2 cells following transplantation of untrained cKit+ HSPCs, or *M. avium*-trained cKit+ HSPCs, IA-HSCs, or trained HSPCs, excluding IA-HSCs(non-IA-HSCs) with rescue bone marrow (n=5-7).

(G) Donor—derived lineage distribution in recipients described in (E).

(H) Spleen weights at 12 weeks post-transplant followed by 4 weeks of *M. avium* infection (n=5-7).

(I) CFUs from donor-derived BMDMs at 4 hours post-infection (n=4-6 technical replicates).

Data are representative of two independent experiments. Mean ± SD. Statistics: unpaired two-tailed t test with Welch’s correction (A, C); one-way ANOVA with Tukey’s multiple comparisons (E–H). ns=nonsignificant; ***$P < 0.001$.

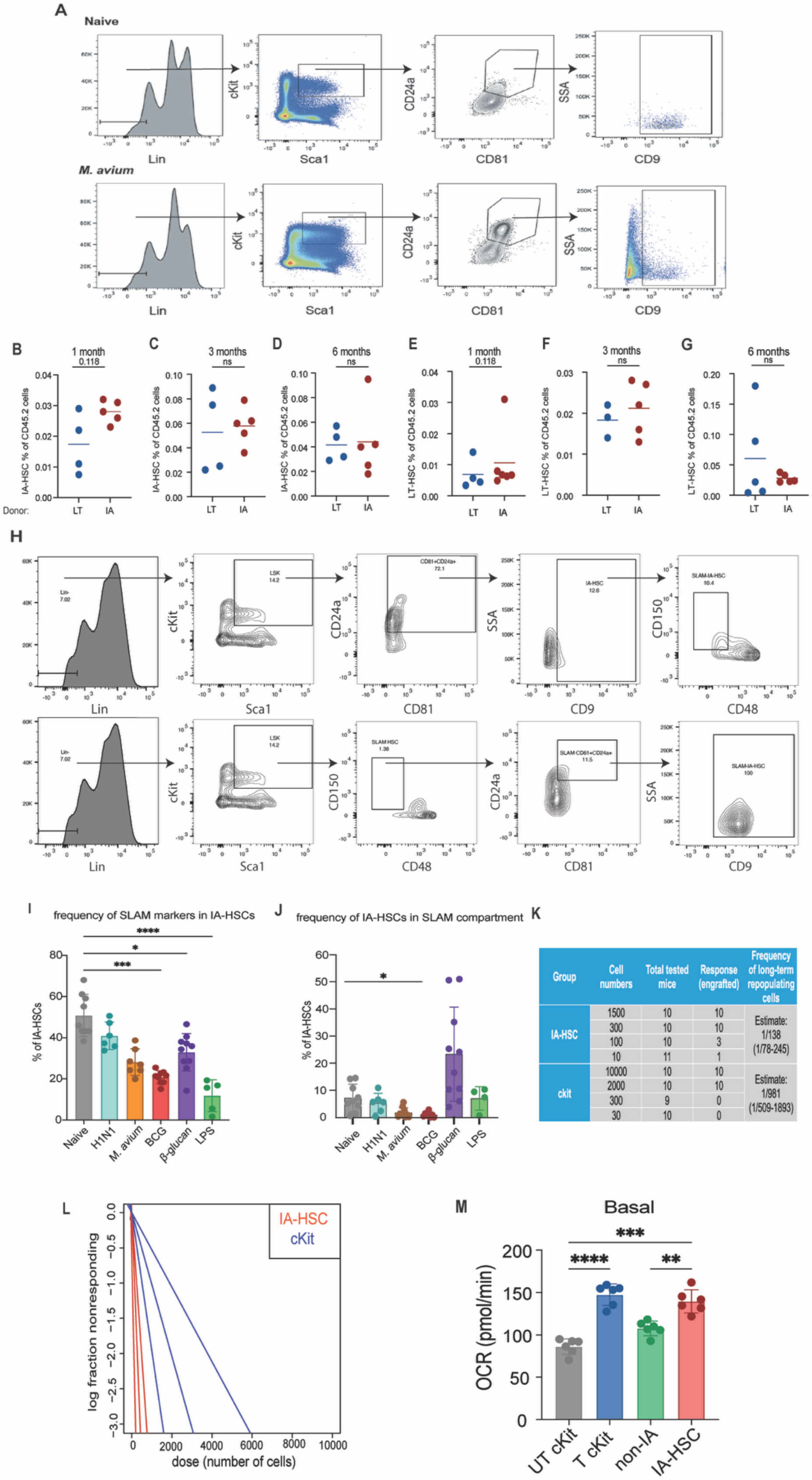


**K**

| Group | Cell numbers | Total tested mice | Response (engrafted) | Frequency of long-term repopulating cells |
| --- | --- | --- | --- | --- |
| IA-HSC | 1500 | 10 | 10 | Estimate: 1/138 (1/78-245) |
| | 300 | 10 | 10 | |
| | 100 | 10 | 3 | |
| | 10 | 11 | 1 | |
| ckit | 10000 | 10 | 10 | Estimate: 1/981 (1/509-1893) |
| | 2000 | 10 | 10 | |
| | 300 | 9 | 0 | |
| | 30 | 10 | 0 | |

**Figure S2. Related to Figure 2, Transplantation of IA-HSC and LT HSC does not alter donor-derived IA-HSC frequency in recipients.**

(A) Representative flow-cytometry gating strategy for IA-HSCs in Naïve and *M. avium* infected mice ($Lin^{-}Sca^{+}cKit^{+}CD81^{+}CD24a^{+}CD9^{+}$).

(B-D) Frequency of IA-HSCs within donor-derived CD45.2 cells at 1, 3, and 6 months following transplantation of 3,000 CD45.2 IA-HSCs or 250 untrained LT-HSCs together with $2 \times 10^5$ CD45.1 rescue bone marrow (n = 4–7).

(E-G) Frequency of LT-HSCs within donor-derived CD45.2 cells at the indicated time points in the same recipients.

(H) Representative flow-cytometry gating strategies for SLAM-IA-HSCs ($Lin^{-}Sca^{+}cKit^{+}CD81^{+}CD24a^{+}CD9^{+}CD150^{+}CD48^{-}$).

(I) The frequency of SLAM-HSCs within IA-HSCs upon challenge with different inflammatory training agents (n=5-10).

(J) The frequency of IA-HSCs within SLAM-HSCs upon challenge with different inflammatory training agents (n=5-10).

(K) Summary of transplant groups and injecting cell numbers in the extreme limiting dilution assay (ELDA) experiment.

(L) Frequency of long-term repopulating cells within IA-HSCs vs $cKit^{+}$ HSPCs (n=9-11).

(M) Basal respiration of BMDMs derived from naive vs *M. avium* trained HSPCs, IA-HSCs, or non-IA-HSCs (n=6).

(A-F) are representative of one experiment. G-J data are representative of two independent experiments. Mean ± SD. Statistics: unpaired two-tailed t test with Welch’s correction (A–F); one-way ANOVA with Tukey’s multiple comparisons (J). ns=nonsignificant; **$P < 0.01$; ***$P < 0.001$; ****$P < 0.0001$.

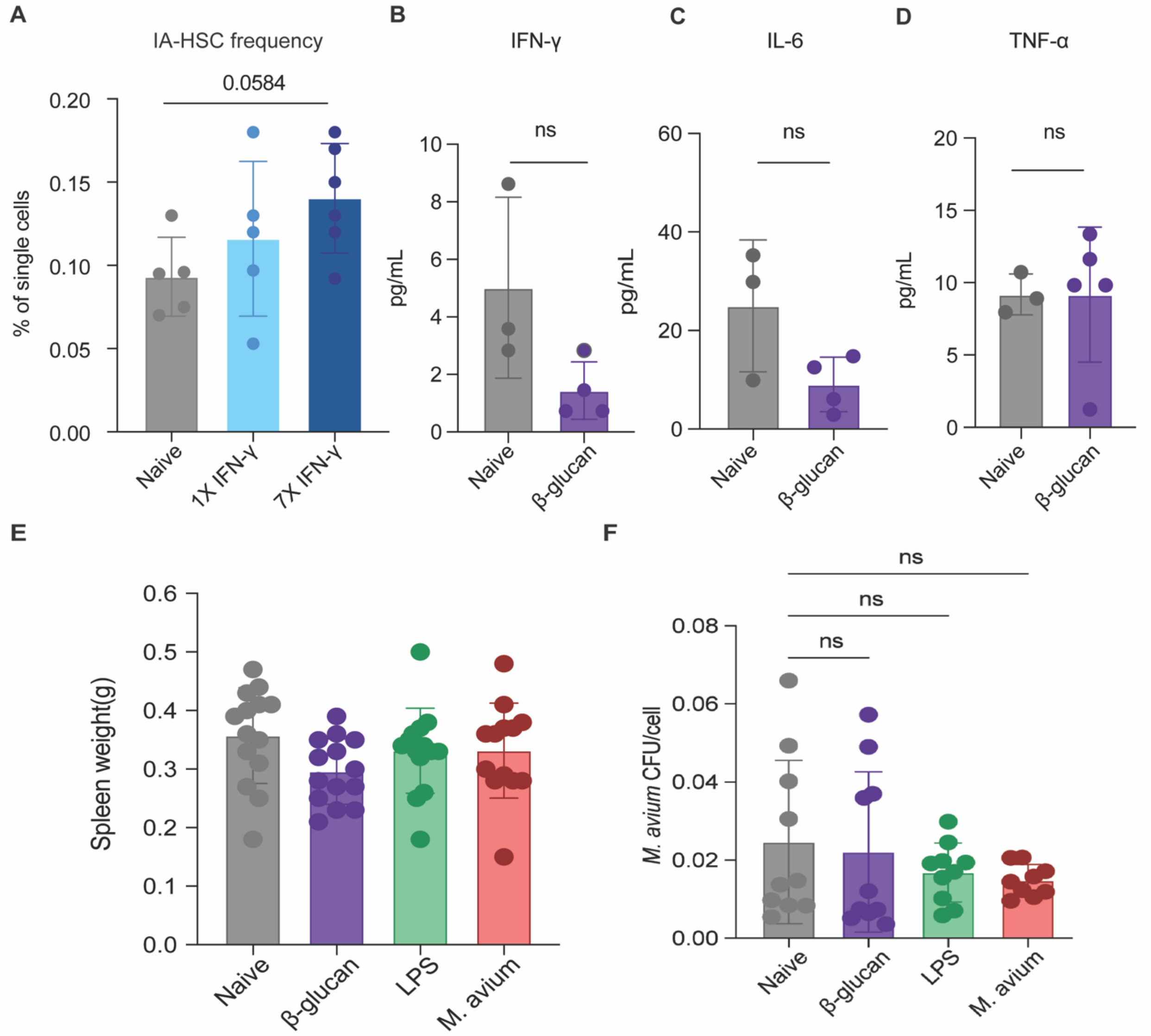


**Figure S3. Related to Figure 3. IA-HSC responses to inflammatory training and functional outcomes after transplantation.**

(A) Frequency of IA-HSCs in the bone marrow following repeated IFN-γ administration (1X or 7X IFN-γ) (n=5-6).

(B) IFN-γ production in mouse serum 1 month after β-glucan stimulation (n=3-5).

(C) IL-6 production in mouse serum 1 month after β-glucan stimulation (n=3-5).

(D) TNF-α production in mouse serum 1 month after β-glucan stimulation (n=3-5)

(E) Spleen weights of recipients at 12 weeks post-transplant, followed by 4 weeks of *M. avium* infection (n=6-8).

(F) CFU counts from donor-derived BMDMs at 4 hours post-infection. (n=4-6 technical replicates).

(E) is representative of two independent experiments; (B) and (C) show pooled data from two independent experiments. Mean ± SD. Statistics were determined using one-way ANOVA with Tukey’s multiple comparisons (A-D), unpaired two-tailed t test with Welch’s correction (E-G). ns=nonsignificant; $*P < 0.05$; $***P < 0.001$; $****P < 0.0001$.

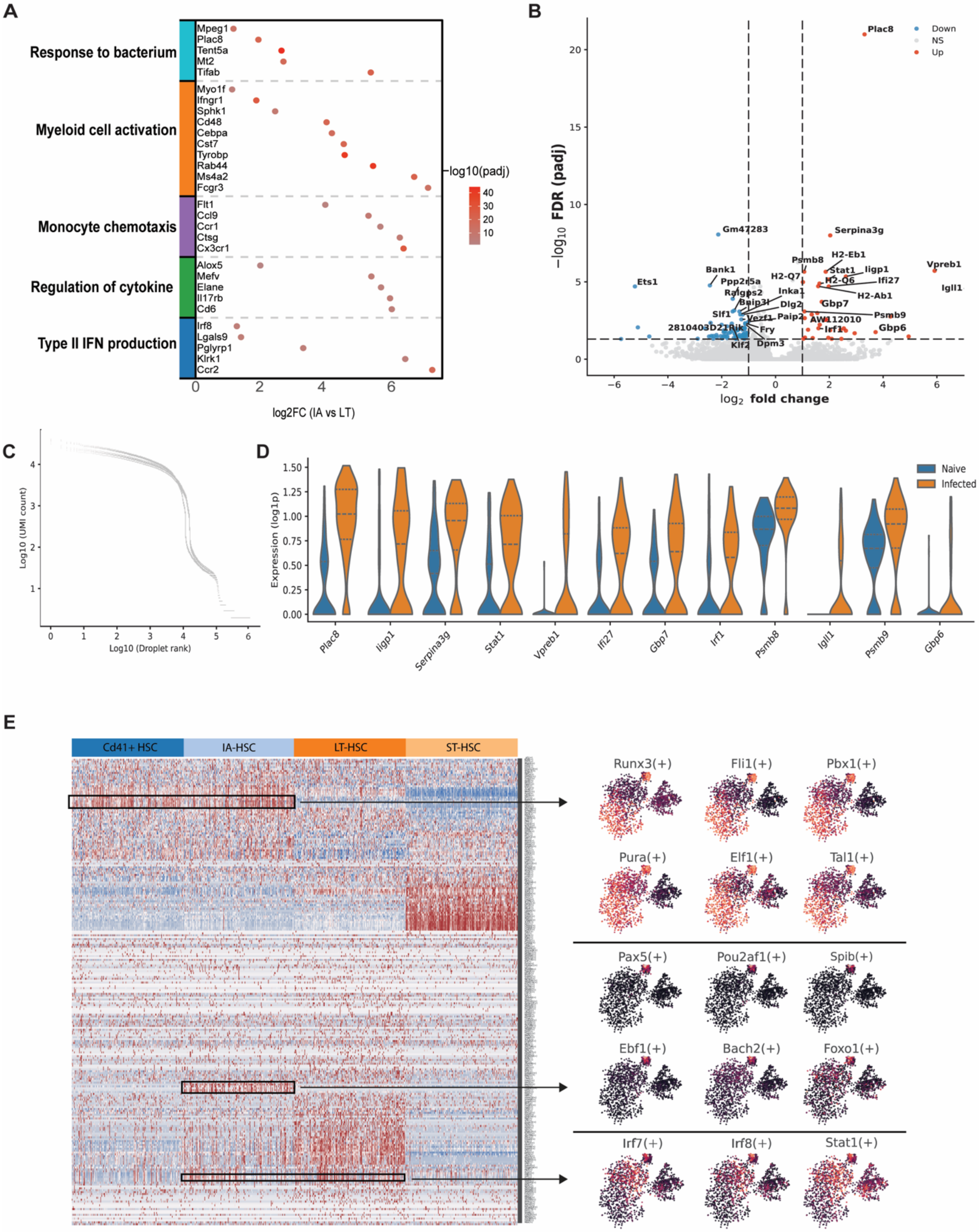


**Figure S4. Related to Figure 4. Transcriptomic signatures and regulatory programs of IA-HSCs following *M. avium* infection.**

(A) Over-representation analysis (ORA) gene ontology pathways enriched in bulk-RNAseq of IA-HSCs vs. LT-HSCs.

(B) Differentially expressed genes (DEG) by scRNAseq of *M. avium*-infected vs naïve IA-HSCs highlighting interferon effectors (*Irf1, Stat1*), innate defense (*Gbp6, Gbp7*), *Plac8*, antigen presentation genes, and *Psmb8*. Padjust<0.1; |log2FC>1|, by t-test.

(C) A knee plot illustrating quality control metrics used for scRNA-seq.

(D) Raincloud plots showing representative upregulated genes in *M. avium*-infected IA-HSCs by scRNAseq.

(E) Regulon specificity analysis of scRNA-seq data, identifying IA-HSC-specific transcription factor regulons.

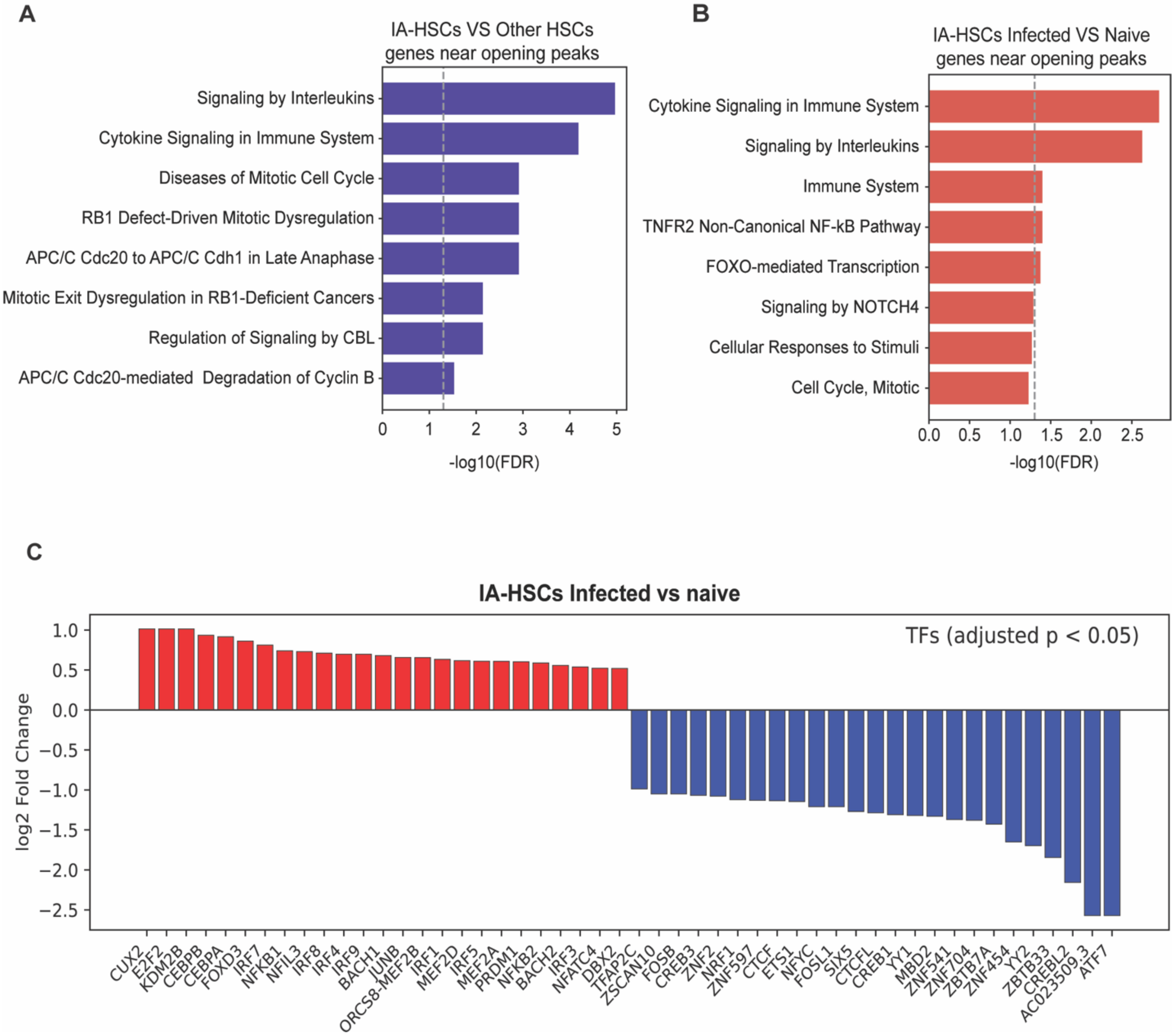


**Figure S5. Related to Figure 5. Chromatin Accessibility, transcription factor motifs, and cross-species embedding of IA-HSCs.**

(A) GO pathway enrichment of genes linked to accessible chromatin regions in IA-HSCs versus other HSCs.

(B) GO pathway enrichment of genes linked to accessible chromatin regions in infected versus naive IA-HSCs.

(C) Comparison of IA-HSCs with other HSCs. scATAC-seq TF motif enrichment of IA-HSCs versus all other HSC subsets, independent of infection status, identifies IA-HSC-specific regulatory factors and accessible chromatin regions distinguishing IA-HSCs.

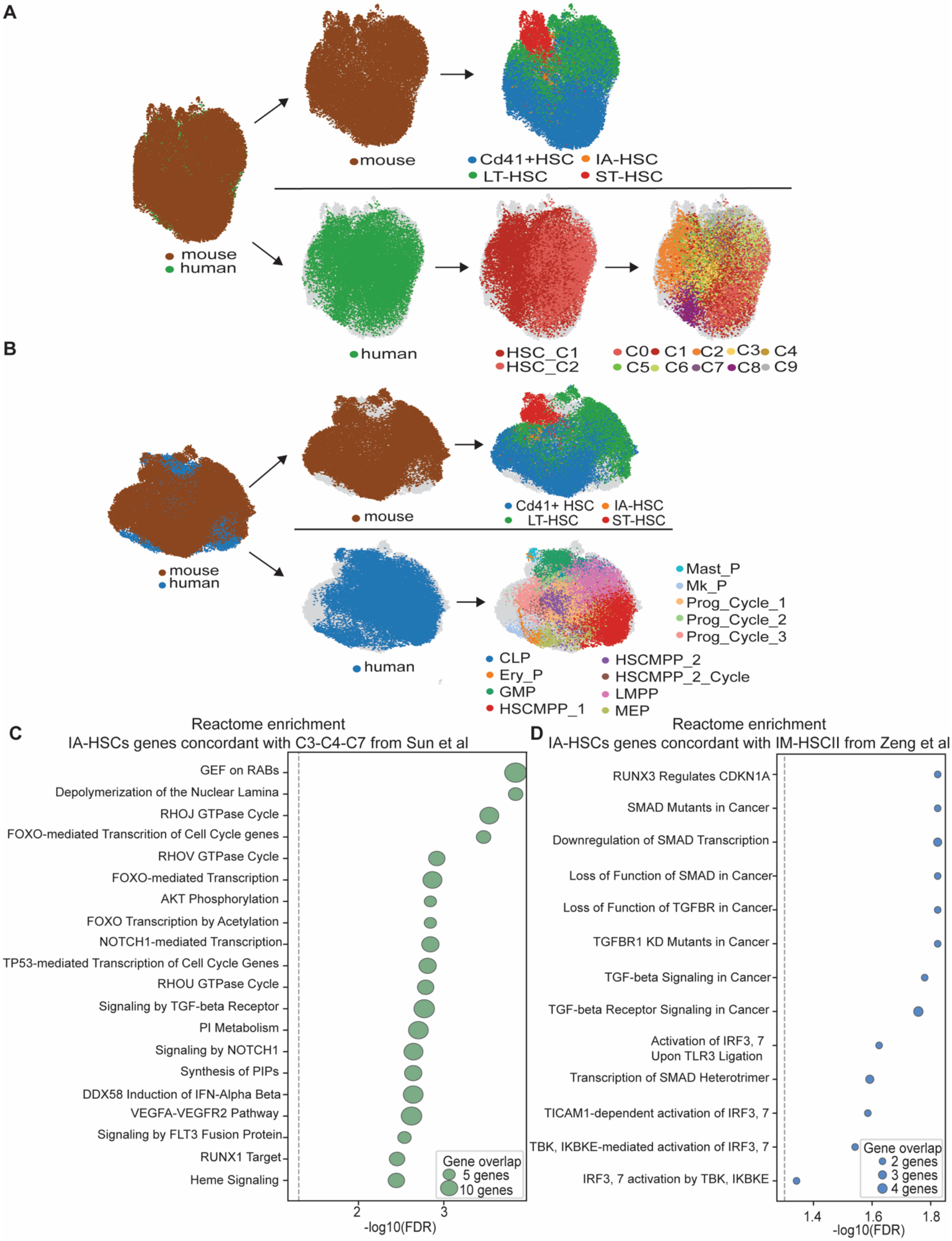

A
mouse
human
mouse
Cd41+HSC
IA-HSC
LT-HSC
ST-HSC
human
HSC_C1
HSC_C2
C0
C1
C2
C3
C4
C5
C6
C7
C8
C9
B
mouse
human
mouse
Cd41+ HSC
IA-HSC
LT-HSC
ST-HSC
human
Mast_P
Mk_P
Prog_Cycle_1
Prog_Cycle_2
Prog_Cycle_3
CLP
Ery_P
GMP
HSCMPP_1
HSCMPP_2
HSCMPP_2_Cycle
LMPP
MEP
C
Reactome enrichment
IA-HSCs genes concordant with C3-C4-C7 from Sun et al
GEF on RABs
Depolymerization of the Nuclear Lamina
RHOJ GTPase Cycle
FOXO-mediated Transcrition of Cell Cycle genes
RHOV GTPase Cycle
FOXO-mediated Transcription
AKT Phosphorylation
FOXO Transcription by Acetylation
NOTCH1-mediated Transcription
TP53-mediated Transcription of Cell Cycle Genes
RHOU GTPase Cycle
Signaling by TGF-beta Receptor
PI Metabolism
Signaling by NOTCH1
Synthesis of PIPs
DDX58 Induction of IFN-Alpha Beta
VEGFA-VEGFR2 Pathway
Signaling by FLT3 Fusion Protein
RUNX1 Target
Heme Signaling
Gene overlap
5 genes
10 genes
2
3
-log10(FDR)
D
Reactome enrichment
IA-HSCs genes concordant with IM-HSCII from Zeng et al
RUNX3 Regulates CDKN1A
SMAD Mutants in Cancer
Downregulation of SMAD Transcription
Loss of Function of SMAD in Cancer
Loss of Function of TGFBR in Cancer
TGFBR1 KD Mutants in Cancer
TGF-beta Signaling in Cancer
TGF-beta Receptor Signaling in Cancer
Activation of IRF3, 7
Upon TLR3 Ligation
Transcription of SMAD Heterotrimer
TICAM1-dependent activation of IRF3, 7
TBK, IKBKE-mediated activation of IRF3, 7
IRF3, 7 activation by TBK, IKBKE
Gene overlap
2 genes
3 genes
4 genes
1.4
1.6
1.8
-log10(FDR)

**Figure S6. Related to Figure 6. Cross-species embedding of IA-HSCs.**

(A) Cross-species integration of the IA-HSC dataset with a human BCG-vaccinated dataset. Species and HSC subclass annotations are shown. Conserved neighborhood structures and shared IA-HSC-like populations are observed across datasets.

(B) Similarly to (B), cross-species integration of the IA-HSC dataset with a published human TNF-α/LPS-stimulated dataset.

(C) Reactome pathway enrichment of genes concordant between IA-HSCs and human C3/C4/C7 HSC clusters identified by coefficient analysis.

(D) Similarly to (C), Reactome pathway enrichment of genes concordant between IA-HSCs and human IM-HSCII cells.

**Table S1. scRNA-seq and scATAC-seq sorted populations.**

| Hematopoietic cell type | Cellular fraction | Cell markers |
| --- | --- | --- |
| LT-HSCs | $Kit^+$ | $Lin^-cKit^+CD150^+CD48^-Flk2^-CD34^-$ |
| MPP3 | $cKit^+$ | $Lin^-cKit^+CD150^-CD48^+Flk2^-CD34^+$ |
| GMP | $cKit^+$ | $Lin^-cKit^+CD41^-CD16/CD32^+$ |
| $CD41^+$HSCs | $cKit^+$ | $Lin^-cKit^+CD150^+CD48^-CD41^+$(Geka and Graf Blood 2013) |
| Inflammatory macrophages | $cKit^-$ | $B220^-Gr1^+Mac\text{-}1^+CD3^-CD11c^-Ly6g^-Ly6c^+$ |
| Neutrophils | $cKit^-$ | $B220^-Gr1^+Mac\text{-}1^+CD3^-CD11c^-Ly6g^+$ |
| B cells | $cKit^-$ | $B220^+Gr1^-Mac\text{-}1^-CD3^-$ |
